# Effect of Bioactive Components Derived from Pulp and Peel Extracts of *Psidium Guajava* on Pancreatic Lipase and their Potential Role in Obesity Management

**DOI:** 10.64898/2026.12.10.772816

**Authors:** Elena Murcia-García, Carlos Martínez-Cortés, Teresa del Castillo-Santaella, Aixa Aguilera-Garrido, Miguel Angel Fernandez-Rodriguez, Julia Maldonado-Valderrama, Diego José López-Cánovas, Fernando Vallejo-Mellado, Juan Antonio Giménez-Bastida, Horacio Pérez Sánchez, Juan José Hernández Morante

## Abstract

Guava (*Psidium guajava*) extracts have been proposed as anti-obesity agents through inhibition of fat absorption, although evidence on their precise mechanisms remains limited. Here, we evaluated the inhibitory potential of pulp and peel extracts on pancreatic lipase and characterized their bioactive composition by mass-spectrometry. Computational analyses were also performed to elucidate their interactions with lipase and other key obesity-related targets. Both extracts reduced pancreatic lipase activity lowering the release of free fatty acids (by 27 ± 4 % and 19 ± 4 %, peel and pulp respectively) though less effectively than orlistat (98 ± 3 %). No significant differences were detected between extracts, although the peel showed slightly higher inhibitory activity under the experimental conditions tested. Docking studies predicted favourable binding poses for Guavin B and Guavinoside C within the catalytic region of pancreatic lipase, consistent with their potential as candidate pancreatic lipase inhibitors. Similarity analyses also indicated strong similarity between the guava compound ellagic acid and the drug rhein. Overall, these findings highlight that guava extracts, particularly its peel, may serve as a promising source of bioactive compounds capable of inhibiting pancreatic lipase in vitro and warrant further investigation to determine their physiological relevance and potential role in obesity management.

## 1. Introduction

Modern dietary patterns, characterized by excessive caloric intake and low nutritional quality, have contributed to a surge in metabolic disorders across the globe (WHO, 2021). Among these, obesity has emerged as a major public health concern because it precedes other pathologies such as insulin resistance, cardiovascular complications, and systemic inflammation (Gadde et al., 2018). According to the World Obesity Federation, more than 1 billion people currently live with obesity, and projections estimate that by 2035, this number will rise to 1.53 billion, affecting more than half of the global adult population (Powis et al., 2025). Despite the availability of various pharmacological, behavioural, and surgical interventions, the prevalence of obesity continues to rise, highlighting the need for complementary strategies that are both effective and sustainable (Williams et al., 2015). In this context, increasing attention has been directed towards natural compounds derived from functional foods, which may offer metabolic benefits with fewer side effects (Reguero et al., 2021; Safe et al., 2024; Shaik Mohamed Sayed et al., 2023).

Among the pharmacological approaches available, inhibition of digestive enzymes involved in fat absorption – especially pancreatic lipase – has proven to be an effective target with lower side-effects than other pharmacological approaches (Padwal & Majumdar, 2007; Subramaniyan & Hanim, 2025). Pancreatic lipase catalyses the hydrolysis of dietary triglycerides into free fatty acids and monoglycerides, facilitating their absorption in the intestine. Orlistat, a well-known lipase inhibitor approved for the treatment of obesity, reduces fat absorption and body weight, but its clinical use is often compromised by gastrointestinal side effects such as oily stools, flatulence, and faecal incontinence (Filippatos et al., 2012; Heck et al., 2000). This has prompted a growing interest in identifying natural lipase inhibitors derived from natural sources, which could serve as functional ingredients in dietary strategies to manage body weight with improved tolerability (X.-D. Hou et al., 2022; Qin et al., 2022).

Within this context, guava (*Psidium guajava*), a tropical fruit belonging to the *Myrtaceae* family, is widely recognized for its rich nutritional profile and diverse pharmacological properties (Sam et al., 2025). Its phytochemical composition includes polyphenols, flavonoids (such as quercetin), carotenoids, and tannins, which contribute to its antioxidant, anti-inflammatory, and antimicrobial activities (Díaz-de-Cerio et al., 2017; Mandal et al., 2022). Various extracts derived from *P. guajava*, including those from leaves, peel, and pulp have been extensively studied for their bioactive properties and therapeutic potential. Guava leaf extract is particularly rich in phenolic acids and alkaloids, and has demonstrated significant antimicrobial, anti-inflammatory, and enzyme-inhibitory activities (Díaz-de-Cerio et al., 2017). These properties have led to its application in managing gastrointestinal disorders (Chechani et al., 2023), diabetes (Müller et al., 2018), and skin conditions (Dewage et al., 2023).

Extracts from the fruit peel and pulp also exhibit notable antioxidant effects, attributed to their high content of polyphenols, carotenoids, and vitamin C. Studies have shown that guava peel contains potent compounds like ellagic acid and kaempferol glycosides, which contribute to its photoprotective and anti-aging potential. The pulp, meanwhile, has been investigated for its ability to modulate lipid metabolism and reduce oxidative stress, making it relevant in the context of obesity and cardiovascular disease (Khan et al., 2025). Several studies have reported pancreatic lipase inhibitory activity of *P. guajava* extracts and by-products. However, these studies have primarily focused on evaluating crude extract activity, with limited characterization of the phytochemicals responsible for the observed effects (Danielski et al., 2025; De Pradhan & De, 2020; Irondi, 2020). Guava peel, one of the major by-products generated during guava processing, has attracted increasing interest as a source of bioactive compounds (Baeza-Jiménez et al., 2026). Given its high content of polyphenols and other phytochemicals, guava peel represents a promising source of bioactive compounds whose valorisation could contribute to the development of sustainable functional ingredients while reducing agro-industrial waste (Dewage et al., 2023; Khan et al., 2025)

Moreover, although pancreatic lipase inhibition by guava extracts has been previously reported, the specific phytochemicals responsible for this activity have not been systematically prioritized or experimentally linked to the observed pancreatic lipase inhibitory activity, and the molecular basis of their potential interaction with pancreatic lipase has not been investigated (Irondi, 2020). Furthermore, previous studies did not integrate comprehensive metabolomic characterization with experimental enzyme inhibition assays and computational approaches to systematically prioritize candidate bioactive compounds. Consequently, the relationship between the phytochemical composition of guava peel and pulp and their contribution to pancreatic lipase inhibitory activity remains insufficiently understood.

To address these knowledge gaps, we employed a multidisciplinary strategy to evaluate the pancreatic lipase inhibitory activity of *P. guajava* extracts, a food matrix rich in secondary metabolites, and to investigate the potential anti-obesity relevance of their bioactive compounds for obesity-related pathways. The *in vitro* pancreatic activity of peel and pulp extract showed a reduction of 27 ± 4% and 19 ± 4%, respectively. Therefore, an HPLC-MS/MS analysis was conducted to identify the main bioactive constituents of the extracts that could contribute to the observed pancreatic lipase inhibitory activity. These compounds were then screened using OBE-DB web server (Murcia García et al., 2026), which integrates cheminformatics and structural bioinformatics tools to predict their potential interactions with molecular targets implicated in obesity, including pancreatic lipase. This integrated approach aims to bridge the gap between chemical characterization and biological relevance, providing a more complete assessment of the functional potential of guava components. Furthermore, our findings contribute to the growing body of evidence supporting the investigation of food-derived natural products as potential modulators of lipid digestion. However, additional studies addressing gastrointestinal digestion, bioaccessibility, safety, and biological effects are required before their potential application in obesity prevention or management can be established.

## 2. Material and methods

### 2.1. Materials

Pancreatin from porcine pancreas was purchased from Sigma-Aldrich® (cat n. P7545), stored at - 20 °C following manufacturer’s instructions. Tributyrin was purchased from Sigma-Aldrich® (W222305) and stored at room temperature. Folin-Ciocalteu reagent was obtained from Sigma-Aldrich® (47641) and stored at room temperature. Titration buffer was prepared in 14.5 mL of TRIS-hydroxymethyl aminomethane (0,3 mM), NaCl (150 mM), CaCl_2_ (1,4 mM), Sodium Taurodeoxycholate (4 mM), adjusted pH at 8 and stored at 4°C. 4-Methylumbelliferyl oleate (4-MUO, substrate) was purchased from Sigma-Aldrich® (cat n. 75164), stored at - 20 °C following manufacturer’s instructions. The stock solution of the substrate (2,5 mM) was prepared using dimethyl sulfoxide (DMSO) as the solvent.

For pH-stat experiments, orlistat was dissolved in methanol and tested at 0.44 mM (final methanol concentration: 5.2%, v/v). The lyophilized guava peel and pulp preparations were separately solubilized in acetone and each preparation was independently tested at two concentrations (1.4 and 1.8 g/L; final acetone concentration: 3.2%, v/v). Acetone was used as the solubilization vehicle because more hydrophilic solvents tested during assay optimization did not adequately solubilize the guava preparations. Independent preparations were used across replicate experiments. Under these experimental conditions, the final concentrations of methanol and acetone used for orlistat and guava preparations, respectively, have previously been shown not to significantly interfere with pancreatin activity (Del Castillo-Santaella et al., 2021). Other more hydrophilic solvents were tested but did not dissolve the extracts. Previous studies have shown that the added amount of methanol (in the case of orlistat) and acetone (in the case of guava extracts) added does not interfere with the activity of pancreatin (Del Castillo-Santaella et al., 2021).

For the fluorescence-based inhibition assay, orlistat and the guava peel and pulp preparations were initially dissolved in DMSO (1 mg/mL) and subsequently diluted in assay buffer. The final DMSO concentration in the reaction mixture was ≤2% (v/v), a concentration that did not affect pancreatin catalytic activity under the assay conditions. All concentrations of the guava preparations used in the biological assays were standardized on a dry-weight basis.

Ultrapure water, cleaned using a Milli-Q water purification system (0.054 μS), was used for the preparation of buffer solutions. All glassware was washed with 10% Micro-90 cleaning solution and exhaustively rinsed with tap water, isopropanol, deionized water, and ultrapure water in this sequence. All other chemicals used were of analytical grades and used as received.

### 2.2. Plant Material and Sample Preparation

Guava fruits (*Psidium guajava* L.) were obtained from a single commercial batch purchased from a local supermarket in Murcia, Spain, at the commercial ripening stage. Fruits of uniform size and without visible defects were selected for the study. Information regarding cultivar, geographical origin, harvest season, and objective maturity indices was not available from the commercial supplier. Prior to processing, the fruits were thoroughly washed to remove any potential residues of phytosanitary residues. The pieces of fruit were peeled off and the peel and pulp cut into small pieces that were introduced in plastic bags and kept at –80 °C for 24 h. The frozen samples were lyophilized using a freeze-drier Alpha 1-4LDplus (Osterode am Harz, Germany) for 1 week, and the resulting dried samples were ground into a fine powder by mechanical agitation. Peel and/or pulp powders were kept in a vacuum desiccator for product preservation.

### 2.3. Evaluation of pancreatic lipase activity

#### 2.3.1. pH-Stat Assay

To assess the enzymatic activity of pancreatic lipase, a pH-Stat titration method was employed, using tributyrin as the substrate and a custom-built automated titrator developed in our laboratory (del Castillo-Santaella et al., 2023). During the assay, free fatty acids (FFA) released by the lipolytic reaction were neutralized by a constant infusion of 0.01 N sodium hydroxide (NaOH), maintaining the pH at 8.0 under controlled temperature of 37 °C and light continuous agitation (Bénarouche et al., 2014; Calvo-Lerma et al., 2019; Carriere et al., 1993; Del Castillo-Santaella et al., 2021b; Okuro et al., 2023; Torcello-Gómez et al., 2011).

The reaction mixture consisted of 0.5 mL of tributyrin combined with 14.5 mL of titration buffer (TRIS-hydroxymethyl aminomethane 36 mg/L, NaCl 9000 mg/L, CaCl_2_ 200 mg/L, Sodium Tauro deoxycholate, the bile salt 4 mM). To this mixture, 0.5 mL of porcine pancreatic lipase (50 µg) and 0.5 mL of the inhibitor were added. The following inhibitors were tested: Orlistat (0.44 mM), peel and pulp extracts of guava.

The percentage of FFA generated during lipolysis was calculated using the following formula:

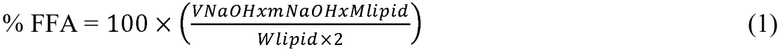

where VNaOH is the volume of NaOH added, mNaOH the molarity of NaOH, Mlipid is the molecular weight of the lipid used, and Wlipid is the mass of lipid used in the reaction. This approach assumes the hydrolysis of one triacylglycerol molecule yields two fatty acid molecules. The pancreatin activity was measured for 10 minutes and after, the inhibitor was added to the mixture and activity was measured for a further 24 minutes.

The slope determination intervals for pancreatin activity were measured as soon as it was added to the mixture. As for the inhibitor, once it had been added, a latency period of 3 minutes was observed until the mixture had been homogenised, after which the slope was determined.

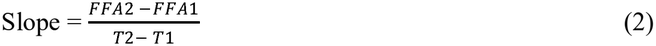

where, FFA2 Free fatty acid 2 in time 2 (T2), FFA1 free fatty acid 1 in time 1 (T1). The linear estimation tool in Excel was used for this calculation.

The enzymatic activity (U/mg dry weight) was determined by calculating the rate of NaOH consumption required to maintain pH stability during reaction. The activity was estimated using the following formula:

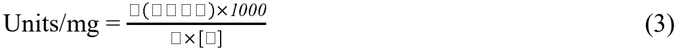

where, R(NaOH) is the rate of NaOH consumption (µmol/min), v is the volume of enzyme solution used (50 µL), [E] represents the enzyme concentration (1 mg/mL dry weight). During the assay, NaOH (0.01 N) was continuously titrated to maintain pH at 8.0 and 37 °C. The pancreatin activity was measured during 8 minutes and after, the inhibitor was added to the mixture and activity was measured for a further 26 minutes. As for the inhibitor, once it had been added, a latency period of 3 minutes was observed until the mixture had been homogenised. The percentage of inhibition fld using the following formula:

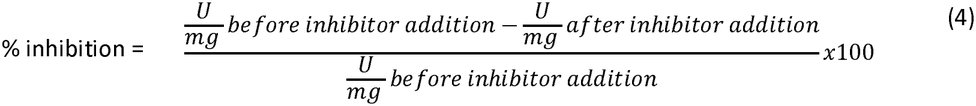

#### 2.3.2. Pancreatin inhibition assay by fluorescence

In this study, 4-methylumbelliferyl oleate (4-MUO) was used as the substrate for pancreatin, which yields fluorescent 4-methylumbelliferone (4-MU) upon hydrolysis. Briefly, the reaction mixture (total volume of 200 µl) contained 98 µl of assay buffer, 50 µl of enzyme solution (1 mg/mL, prepared by dissolving pancreatin in water overnight under continuous agitation, followed by centrifugation at 12,000 rpm for 1 min), 50 µl of inhibitor solution (prepared at various concentrations in assay buffer from a primary extract stock dissolved in DMSO), and 2 µl of 4-MUO substrate (12.5 µM) (X. D. Hou et al., 2020).

Initially, the mixture containing the buffer, enzyme, and inhibitor was pre-incubated for 10 min at 37 °C. The enzymatic reaction was then initiated by adding the substrate (4-MUO). The fluorescence intensity of the generated 4-MU was continuously monitored every minute for 40 min using a multi-mode microplate reader CLARIOstart®. The fluorescent signal was recorded at an excitation wavelength of 340 nm and an emission wavelength of 460 nm. The residual activity of pancreatin in the presence of guava pulp and peel extracts was calculated using the following formula:

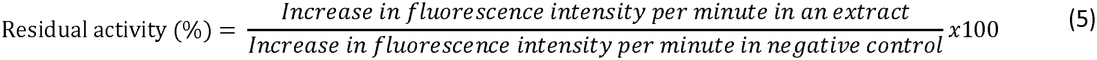

Where, the pancreatin enzyme served as a negative control, and concentrations of 0.25, 0.125, 0.0625, 0.03125, 0.015625 and 0.0078125 mg/ml of guava extract (dry weight) were analysed to calculate the IC50. In each experiment, several controls were carried out: buffer alone, buffer plus enzyme, buffer plus substrate, and buffer with both enzyme and substrate. Four replicates of each experiment were carried out on different days.

### 2.4. Determination of Total Phenolic Content (TPC) and Total Flavonoid Content (TFC) in guava samples

TPC and TFC analysis in the guava samples followed an established methodology described elsewhere (Maggini et al., 2024). We added 10 mL MeOH:H O (80:20, v/v) to 100 mg peel or pulp lyophilized samples and vortexed the mixture for 2 min prior to two consecutive 30-min sonication steps. For TPC, we mixed 0.2 mL phenolic extracts (peel and pulp), 1.8 mL MeOH:H2O (1:1 v/v) and 1 mL Folin-Ciocalteu reagent followed by a 0.5-min vortex. The mixture was supplemented with 3.5 mL Na2CO3 (7.5% w/v) and 3.5 mL H_2_O and then vortexed for 0.5 min. The tubes were covered with aluminium foil, incubated in the dark (30 min at room temperature) and centrifuged at 5000 x rpm for 5 min. For TFC, we prepared a mixture containing 2 mL phenolic extracts (peel and pulp), 0.5 mL AlCl3 (10% w/v) followed by a 0.5-min vortex. Next, the mixture was supplemented with 0.5 mL CH3COOK (1 M) and vortexed for 0.5 min. The tubes were then incubated for 30 min (at room temperature) and centrifuged at 5000 x rpm for 5 min.

TPC (calculated as Gallic acid –GA– equivalents) and TFC (calculated as quercetin equivalents) concentrations were determined in a microplate reader (Infinite M200, TECAN, Grodig, Austria) measuring the absorbance at 730 nm and 430 nm, respectively. GA and quercetin standard curves were prepared in parallel. We used the reaction mixtures in the absence of extracts, gallic acid or quercetin as blank solutions.

### 2.5. Mass-spectrometry characterization of guava extracts

For analytical characterization by UPLC-QTOF-MS, phenolic compounds were extracted separately from the lyophilized peel and pulp samples. Briefly, 1 mL MeOH:H O (80:20, v/v) was added to 100 mg of peel or pulp sample and vortexed the mixture for 2 min prior to sonication for 30 min. Sonicated samples were centrifuged at 15.000 × *g* for 15 min at room temperature and the supernatant transferred to a new tube. The pellet was extracted again (following the same procedure) to obtain a higher quantity of phenolic compounds. We added 0.1% (v/v) acetic acid to the supernatants (<10% MeOH final concentration) to acidify the samples (pH ∼ 3), which were loaded onto 100 mg Bond Elut C18 cartridges (Agilent). Cartridges activation involved the addition of 3 x 1 mL MeOH followed by washing with 3 x 1 mL water before their use. After sample loading, we eluted the compounds from the cartridge in two steps: i) washing the cartridges with 3 x 1 mL water, addition of 500 μL ethyl acetate and collection of the eluate in an eppendorf tube; ii) water drop removal from the eluate, and elution of the products from the cartridge with 1 mL MeOH. The samples obtained (ethyl acetate and MeOH) were filtered using 0.22 μm polyvinylidene fluoride filters (Agilent), evaporated using a Speedvac concentrator (Savant SPD 121P), and the residue diluted in 100 μL MeOH.

To investigate the phenolic compounds profile, we used an Agilent 1290 Infinity UPLC system connected to a 6550 Accurate-Mass quadrupole-time-of flight (QTOF) mass spectrometer (Agilent Technologies, Waldbronn, Germany) equipped with an electrospray interface (Jet Stream Technology). A Poroshell 120 EC-C18 2.7-m column (3.0 × 100 mm; Agilent

Technologies, Santa Clara, CA, USA) was used for the separation of the phenolic compounds. Water (mobile phase – A) and acetonitrile (mobile phase – B) containing 0.1% (v/v) formic acid were the solvents used at a flow rate of 0.4 mL/min. The samples were analysed in negative ion mode and separated using a linear gradient (solvent A used as a reference) as follows: 0 min – 95%; 3 min - 85%; 11 min 70%; 14 min - 50%; 16 min - 10%; 18 min - 10%; 20 min – 95% (initial conditions); 21 min – 95%. The Mass Hunter Qualitative Analysis software (version B.06.00, Agilent) was selected for data analysis. The qualitative analysis of the metabolites present in the extracts of guava followed a target screening strategy reported elsewhere (Ávila-Gálvez et al., 2025). This strategy involved the combination of a range of parameters, including exact mass of the compound of interest (extraction window set at 0.01 *m/z*) according to the molecular formula, elution order, and score (≥90).

### 2.6. In-silico studies

The prediction of the anti-obesity potential of the identified compounds was carried out using the OBE-DB web server (Murcia García et al., 2026) (https://bio-hpc.ucam.edu/obe-db/, accessed on 5 May 2025). This platform integrates two complementary computational strategies: ligand-based virtual screening (LBVS) and structure-based virtual screening (SBVS).

LBVS approaches take advantage of the available knowledge on previously characterized active and inactive molecules, including structural features, physicochemical properties, and binding affinities. In this context, OBE-DB evaluates molecular similarity by comparing the query compounds against database entries based on their three-dimensional shape. These database entries correspond to compounds retrieved from DrugBank (https://go.drugbank.com/), including both approved drugs and compounds under experimental or clinical investigation for obesity treatment. This analysis is performed using the weighted Gaussian algorithm (WEGA) (Yan et al., 2013) which enables the identification of structurally related compounds.

The SBVS workflow implemented in OBE-DB relies on the AutoDock Vina software (Trott & Olson, 2010), which is integrated into the previously published OBE-DB web server (Murcia García et al., 2026). Briefly, user-submitted compounds are subjected to an inverse virtual screening workflow against a curated panel of obesity-related protein targets included in the OBE-DB database. Protein and ligand preparation, docking calculations, and ranking of the predicted protein–ligand complexes are performed automatically according to the standardized computational workflow previously described by Murcia-García et al. (2026). Docking calculations were performed using the default AutoDock Vina parameters implemented in OBE-DB (exhaustiveness = 8, num_modes = 1, energy_range = 4). The resulting protein–ligand complexes were ranked according to the AutoDock Vina scoring function, and the highest-ranked binding pose for each compound was subsequently analyzed using the three-dimensional visualization tools integrated into the OBE-DB platform. The docking protocol, receptor and ligand preparation procedures, target definition, and all computational parameters were identical to those described in the original OBE-DB publication, ensuring the reproducibility of the computational workflow.

### 2.7. Statistical analysis

All data regarding pancreatic lipase activity are presented as mean values accompanied by standard deviations, unless otherwise specified. To quantify the overall inhibitory impact of each tested compound, the area under the curve (AUC) was calculated from lipolysis progression data.

For paired before-and-after measurements, a paired Student’s t-test was applied. For multiple group comparisons (guava peel, pulp, orlistat), one-way ANOVA followed by Tukey’s post hoc test was conducted to identify significant differences between groups. All statistical tests were based on at least n = 3 independent experiments. Pancreatic lipase inhibition experiments were performed in at least three independent experiments using independently prepared peel and pulp samples.

Dose-response curves derived from inhibitor assays were analysed through nonlinear regression, fitting a variable slope model to the data using Prism 8.0 software (GraphPad Software, San Diego, CA, USA). All statistical tests were based on data obtained from a minimum of three independent experiments, and a p-value < 0.05 was considered statistically significant.

## 3. Results and discussion

### 3.1. Effect of peel and pulp extract on pancreatic lipase

The activity of pancreatic lipase was evaluated using the pH-stat method (del Castillo-Santaella et al., 2023). Figure 1 shows the activity of pancreatic lipase, which exhibited maximum activity under the experimental conditions. Orlistat was assayed as a positive control of the inhibition and was added after 10 min, which showed a higher inhibition degree on this enzyme as previously reported (Del Castillo-Santaella et al., 2015; Subramaniyan & Hanim, 2025). FFA release was practically abolished. However, the addition of orlistat delayed the inhibition between 2 and 3 min, suggesting that a certain amount of time is required to achieve inhibition. In the same conditions, the addition of guava pulp and peel extracts showed pancreatic lipase inhibitory activity, as fatty acid release was 19% and 27%, respectively. The reaction rate of the pancreatin and different inhibitors was calculated to quantify this reduction (Table 1).

**Table 1.** Enzymatic activity of pancreatin before and after the addition of orlistat or guava extracts.

|  | *a, bSlope before inhibitor addition* | *a, bSlope after inhibitor addition* | *U/mg at 8 min (Before inhibitor addition)* | *U/mg at 30 min (After inhibitor addition)* | *Inhibition (%)* |
|---|---|---|---|---|---|
| *Lipase* | *2,735\*±0,005* | *2,279\*±0,002* | *47 ± 5* | *39 ± 4* | *17 ± 1* |
| *Orlistat* | *2,754\*±0,003* | *0,149\*±0,002* | *47 ± 5* | *1 ± 3* | *98 ± 3* |
| *Guava peel* | *2,330\* ±0,003* | *1,093\* ±0,031* | *41 ± 8* | *30 ± 5* | *27 ± 4* |
| *Guava pulp* | *2,678\*±0,004* | *2,226\*±0,001* | *37 ± 6* | *30 ± 3* | *19 ± 4* |

**Figure 1.**
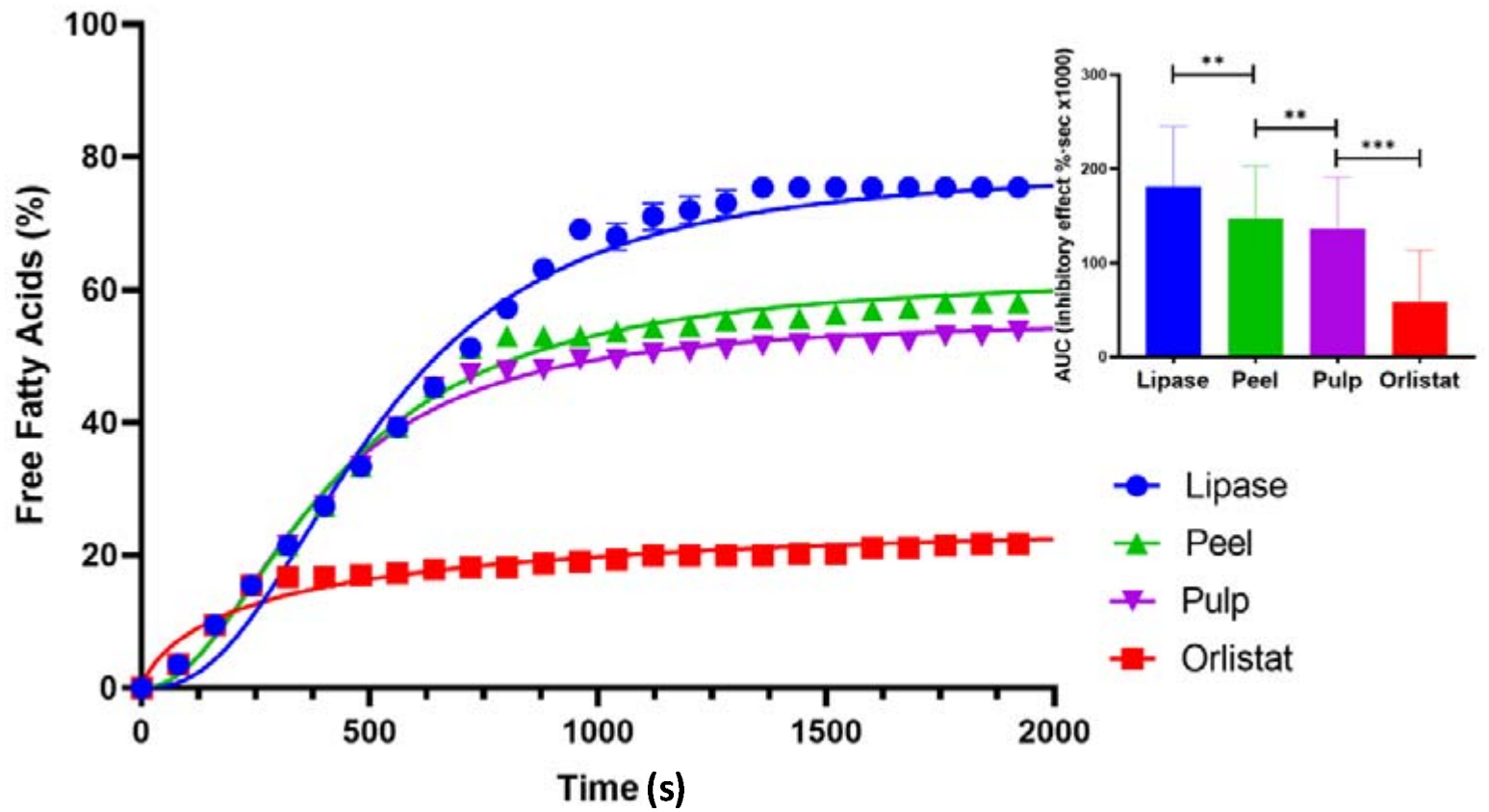
Time course of free fatty acid (FFA) release (%) during the pancreatic lipase assay. The pancreatin, orlistat, lyophilized guava peel extract, and lyophilized guava pulp extract are represented in blue, red, green, and purple, respectively. Orlistat or guava extracts were added after 10 min, as indicated in the graph. Data are presented as mean ± SD (n = 3 independent experiments). Error bars represent SD. Statistical significance: *p < 0.05.

The rate of fatty acid release was calculated using the slope of the line before and after inhibitors were added. After the addition of these inhibitors, inhibition begins after approximately 3 min. Table 1 shows the percentage of FFA release per minute in each condition. The pancreatin showed 2,735 ± 0,005 % release of FFA per min. In the case of pancreatin, no inhibitors were added, and the FFA release rate was 2,279%/min. This decrease could be due to the dilution that occurs when more volume is added. When orlistat was added, FFA release decreased 18-fold. However, after the addition of guava peels and guava pulp extracts the release of FFA showed a 2.1-fold and 1.2-fold reduction, respectively.

Figure 2 shows the kinetics of pancreatin expressed in units per mg of dry weight per minute. The results showed in all the conditions four steps: when the pancreatin enzyme was added, the activity increased (Figure 2, the first 4 minutes) and then it attained a pseudo-plateau obtaining similar values of activity (minutes 4 to 8). In minute 8, inhibitors were added, showing a continuous activity decrease for 2-4 min. Finally, the inhibition remained stable. The mean pancreatin activity was calculated once the inhibitor was added. As shown in Figure 2, the pancreatin activity was almost completely suppressed after the addition of orlistat, whereas guava peel and pulp reduced pancreatin activity by almost 27 % and 19 %, respectively, based on the residual enzyme activity values reported in Table 1. This assay corroborated the results previously obtained, where the peel extract showed a slightly greater inhibition than the pulp extract.

**Figure 2.**
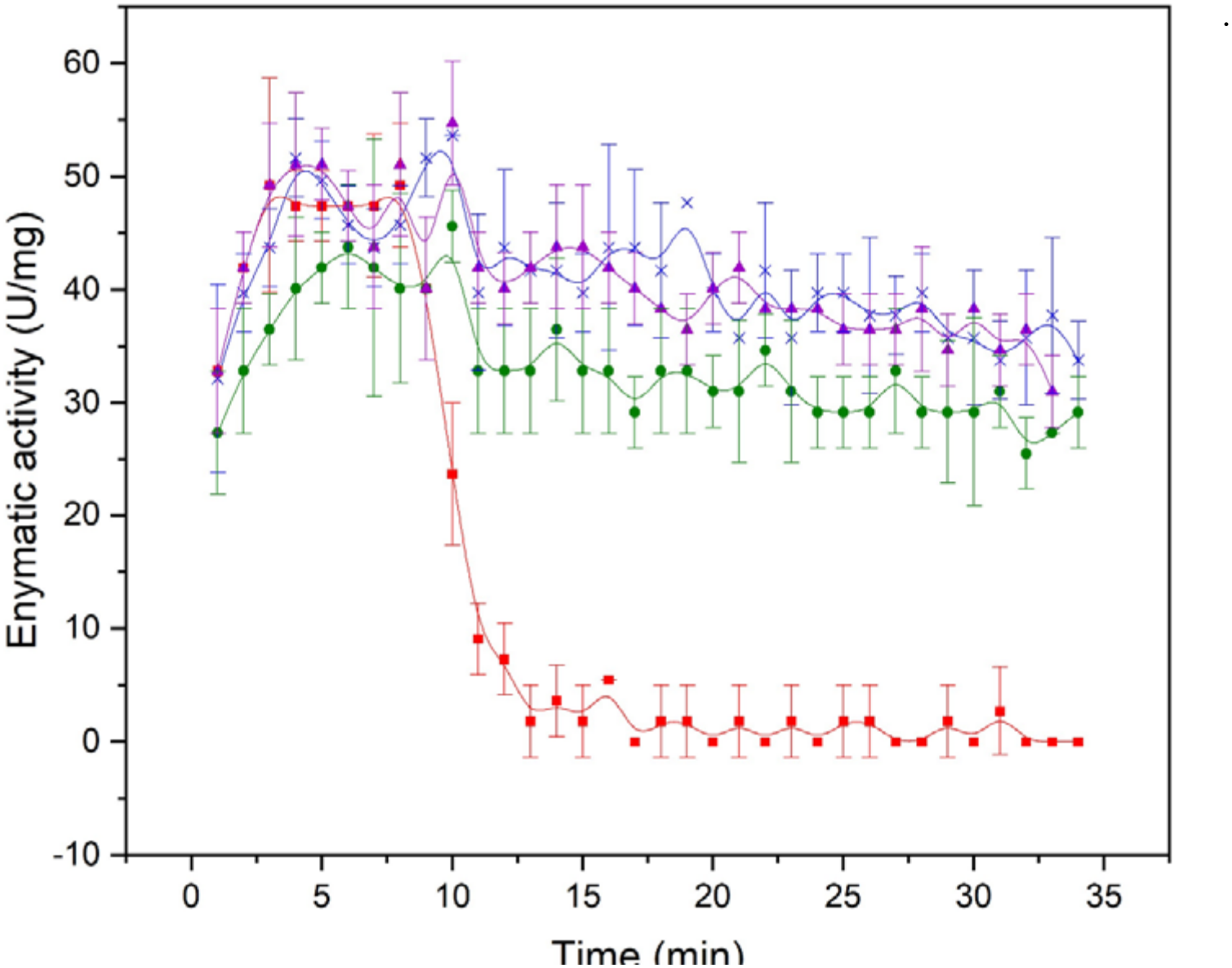
Pancreatic lipase activity expressed as units/mg measured in pancreatin, pancreatin and orlistat, pancreatin and guava peel lyophilized, and pancreatin and pulp lyophilized are represented in blue, red, green, and purple, respectively. Data are presented as mean ± SD (n = 3 independent experiments). Error bars represent SD.

To confirm these findings, residual pancreatin activity was evaluated using fluorescence measurements (Figure 3). In agreement with our previous findings, the peel extract demonstrated stronger inhibitory activity than the pulp extract, which exhibited only slight inhibition. Specifically, an IC50 of 0.05 mg/ml was observed for the peel extract, whereas 0.2 mg/ml of the pulp extract was required to achieve 50 % inhibition of pancreatin activity.

**Figure 3.**
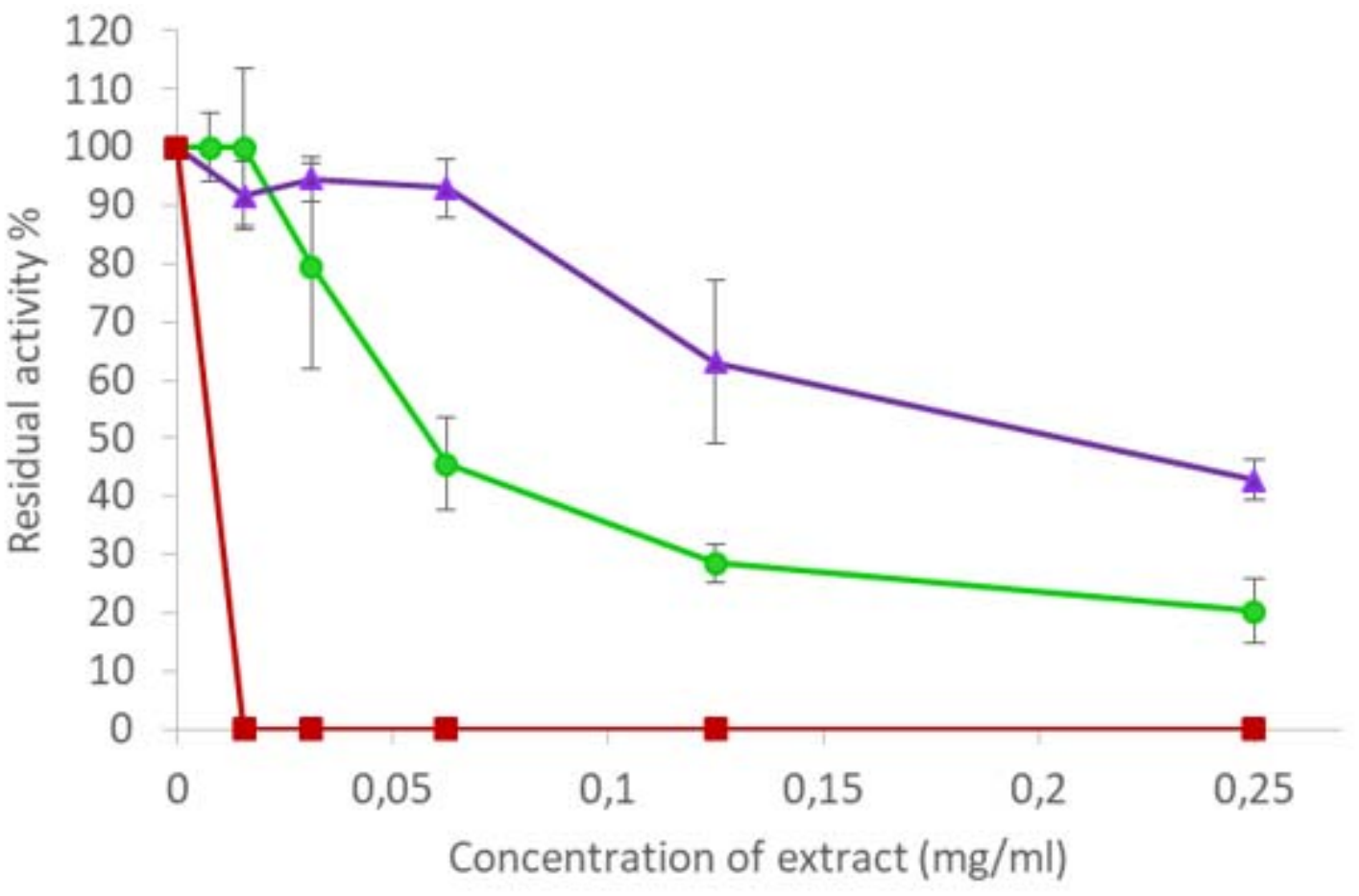
Percentage of residual activity for 0.25, 0.125, 0.00625, 0.03125; 0.015625; and 0.0078125 mg/mL of pancreatin with guava pulp lyophilized extract (purple triangles), pancreatin with guava peel extract (green circles), and pancreatin with orlistat (red squares) on a dry weight basis. Data are presented as mean ± SD (n = 3 independent experiments). The error bars represent the SD. Statistical significance: *p < 0.05.

Higher concentrations of the guava extract were not tested because the concentration of pancreatin used per well was 0.25 mg/ml.

### 3.2. Identification of the (poly)phenolic compounds in guava peel and pulp extracts

Based on the role of phenolics as one of the major groups of natural bioactive compounds, we hypothesized that these molecules might be behind, at least in part, the effect observed on the lipase activity. The higher TCP (42.8 GA-eq/g d.w.) and TFC (0.53 mg Q-eq/g d.w.) levels observed in the peel extracts compared with those obtained in the pulp (24,7 mg GA-eq/g d.w. and 0.02 mg Q-eq/g d.w., respectively) align with this hypothesis. These results open the door for the identification of which of the molecules could exert these effects. This requires the characterization of the (poly)phenolic content. However, information on the profile of these molecules is scant and focused on guava leaves and/or its by-products (Díaz-de-Cerio et al., 2023), justifying further analyses to obtain a more complete picture of the axis guava-phenolics-health benefits.

Compounds present in guava peel and pulp extracts were identified by mass spectrometry. The UHPLC-QTOF-MS chromatograms of guava peel and pulp extracts are presented in Supplementary Figure S2, providing an overview of their respective chromatographic profiles. Metabolites without fragments were identified with level 3 according to the metabolomics consortium (Sumner et al., 2007). Metabolites with fragments were tentatively confirmed by exact mass, isotopic pattern, fragments (AutoMS at 20ev of collision energy), libraries (Metlin, HMDB and CEU Mass Mediator) and bibliography. The mass-spectrometry analysis revealed more than 46 bioactive compounds in both pulp and peel (Table 2). The most abundant were flavan-3-ols (catechin, epicatechin, gallocatechin isomers), procyanidins and prodelphinidins, ellagitannins (pedunculagin, casuarinin, geraniin isomers), ellagic acid derivatives, and a wide variety of flavonol glycosides (quercetin and myricetin conjugates). Across both matrices, flavan-3-ols and their oligomers represented one of the most abundant groups, followed by ellagitannins. Interestingly, the peel showed higher relative MS signal intensities for several bioactive compounds compared with the pulp, particularly for galloylated catechins, procyanidin trimers, geraniin isomers, and quercetin-derived glycosides. The AUC values reported in Table 2 represent relative MS signal responses and should not be interpreted as absolute metabolite concentrations, since compound-specific calibration with authentic standards was not performed. In addition, the LC-QTOF-MS analysis was not designed for absolute quantification, and therefore the reported AUC values should be interpreted only as relative MS signal responses. Targeted quantitative analyses using authentic standards will be necessary to establish the concentrations of the major metabolites and their relationship with pancreatic lipase inhibition.

**Table 2.** Identification of phenolic compounds in *Psidium guajava L*. peel and pulp by mass-spectrometry.

| No | Compound | rt (min) | *m/z* Exp | *m/z* Calc | Molecular Formula | Score | Error (ppm) | AUC pulp | AUC peel |
|---|---|---|---|---|---|---|---|---|---|
| 1 | Prodelphinidin B isomer | 3.9 | 609.1275 | 609.1250 | C<sub>30</sub>H<sub>26</sub>O<sub>14</sub> | 97.8 | 3.9 | 196664 | 346098 |
| 2 | Pedunculagin/Casuariin isomer 1 | 5.9 | 783.0718 | 783.0686 | C<sub>34</sub>H<sub>24</sub>O<sub>22</sub> | 98.6 | 4.0 | 259036 | 55571 |
| 3 | Prodelphinidin Dimer isomer 1 | 7.3 | 593.1324 | 593.1301 | C<sub>30</sub>H<sub>26</sub>O<sub>13</sub> | 96.5 | 3.8 | 893811 | 893057 |
| 4 | (epi)-gallocatechin isomer 1 | 7.8 | 305.0686 | 305.0667 | C<sub>15</sub>H<sub>14</sub>O<sub>7</sub> | 95.6 | 3.7 | 5032157 | 5862407 |
| 5 | Vescalagin/castalagin isomer | 7.9 | 933.0686 | 933.0640 | C<sub>41</sub>H<sub>26</sub>O<sub>26</sub> | 99.2 | 4.9 | 166677 | 44489 |
| 6 | Uralenneoside | 9.4 | 285.0621 | 285.0616 | C<sub>12</sub>H<sub>14</sub>O<sub>8</sub> | 97.8 | 1.8 | 67170 | 81148 |
| 7 | Pedunculagin/Casuariin isomer 2 | 9.5 | 783.0718 | 783.0686 | C<sub>34</sub>H<sub>24</sub>O<sub>22</sub> | 98.4 | 4.0 | 354269 | 75882 |
| 8 | Geraniin isomer 2 | 9.6 | 951.0787 | 951.0745 | C<sub>41</sub>H<sub>28</sub>O<sub>27</sub> | 99.6 | 4.4 | 134508 | 0 |
| 9 | Procyanidin B isomer 1 | 10.0 | 577.1373 | 577.1351 | C<sub>30</sub>H<sub>26</sub>O<sub>12</sub> | 95.6 | 3.8 | 4711140 | 2262890 |
| 10 | Galloyl(epi)catechin-(epi)gallocatechin | 10.3 | 745.1445 | 745.1410 | C<sub>37</sub>H<sub>30</sub>O<sub>17</sub> | 96.9 | 4.6 | 86482 | 123367 |
| 11 | Procyanidin B isomer 2 | 10.4 | 577.1373 | 577.1351 | C<sub>30</sub>H<sub>26</sub>O<sub>13</sub> | 99.4 | 3.8 | 439273 | 543537 |
| 12 | Tellimagrandin I isomer | 10.7 | 785.0881 | 785.0843 | C<sub>34</sub>H<sub>26</sub>O<sub>22</sub> | 99.1 | 4.8 | 158302 | 291476 |
| 13 | Procyanidin trimer isomer 1 | 11.2 | 865.2028 | 865.1985 | C<sub>45</sub>H<sub>38</sub>O<sub>18</sub> | 97.5 | 4.9 | 743692 | 418976 |
| 14 | Catechin | 11.2 | 289.0728 | 289.0718 | C<sub>15</sub>H<sub>14</sub>O<sub>6</sub> | 96.7 | 3.4 | 14025227 | 11586179 |
| 15 | (epi)-catechin | 11.2 | 289.0728 | 289.0718 | C<sub>15</sub>H<sub>14</sub>O<sub>6</sub> | 96.7 | 3.4 | 19528033 | 21629783 |
| 16 | Procyanidin trimer isomer 2 | 11.4 | 865.2028 | 865.1985 | C<sub>45</sub>H<sub>38</sub>O<sub>18</sub> | 97.5 | 4.9 | 334210 | 161753 |
| 17 | Galloyl-(epi)catechin trimer isomer 1 | 12.1 | 1017.2123 | 1017.2095 | C<sub>52</sub>H<sub>42</sub>O<sub>22</sub> | 99.7 | 2.7 | 38713 | 0 |
| 18 | (epi)-gallocatechin isomer 2 | 12.3 | 305.0686 | 305.0667 | C<sub>15</sub>H<sub>14</sub>O<sub>7</sub> | 95.5 | 3.7 | 6143467 | 8019000 |
| 19 | Tellimagrandin I isomer | 12.5 | 785.0881 | 785.0843 | C<sub>34</sub>H<sub>26</sub>O<sub>22</sub> | 98.4 | 4.8 | 77422 | 51130 |
| 20 | Galloyl-(epi)catechin trimer isomer 2 | 12.9 | 1017.2123 | 1017.2095 | C<sub>52</sub>H<sub>42</sub>O<sub>22</sub> | 98.1 | 2.7 | 39405 | 0 |
| 21 | Procyanidin gallate isomer | 13.5 | 729.1500 | 729.1461 | C<sub>37</sub>H<sub>30</sub>O<sub>16</sub> | 96.8 | 4.9 | 136300 | 104722 |
| 22 | Myricetin hexoxide isomer 2 | 13.6 | 479.0852 | 479.0831 | C<sub>21</sub>H<sub>20</sub>O<sub>13</sub> | 97.8 | 4.3 | 0 | 3070711 |
| 23 | Vescalagin/castalagin isomer | 13.8 | 933.0679 | 933.0640 | C<sub>41</sub>H<sub>26</sub>O<sub>26</sub> | 88.3 | 4.1 | 166677 | 44489 |
| 24 | Myricetin-arabinoside/xylopyranoside isomer 1 | 13.9 | 449.0740 | 449.0725 | C<sub>20</sub>H<sub>18</sub>O<sub>12</sub> | 98.3 | 4.1 | 36559 | 243911 |
| 25 | Myricetin-arabinoside / xylopyranoside isomer 2 | 14.2 | 449.0740 | 449.0725 | C<sub>20</sub>H<sub>18</sub>O<sub>12</sub> | 98.0 | 4.1 | 0 | 29393 |
| 26 | Myricetin-arabinoside/xylopyranoside isomer 3 | 14.9 | 449.0740 | 449.0725 | C<sub>20</sub>H<sub>18</sub>O<sub>12</sub> | 98.6 | 4.1 | 0 | 602266 |
| 27 | Myricetin hexoxide isomer 3 | 15.0 | 479.0852 | 479.0831 | C<sub>21</sub>H<sub>20</sub>O<sub>13</sub> | 97.0 | 4.3 | 0 | 3070711 |
| 28 | Myricetin hexoxide isomer 4 | 15.2 | 479.0852 | 479.0831 | C<sub>21</sub>H<sub>20</sub>O<sub>13</sub> | 97.0 | 4.3 | 0 | 257033 |
| 29 | Quercetin-galloylhexoside isomer | 15.6 | 615.1014 | 615.0992 | C<sub>28</sub>H<sub>24</sub>O<sub>16</sub> | 99.1 | 4.6 | 618464 | 1309625 |
| 30 | Ellagic acid deoxyhexoside | 15.8 | 447.0591 | 447.0569 | C<sub>20</sub>H<sub>16</sub>O<sub>12</sub> | 91.2 | 4.9 | 381948 | 177584 |
| 31 | Quercetin-galloylhexoside isomer | 16.0 | 615.1014 | 615.0992 | C<sub>28</sub>H<sub>24</sub>O<sub>16</sub> | 99.1 | 4.6 | 220646 | 1177093 |
| 32 | Myricetin-arabinoside/xylopyranoside isomer 5 | 16.1 | 449.0740 | 449.0725 | C<sub>20</sub>H<sub>18</sub>O<sub>12</sub> | 98.3 | 4.1 | 0 | 1358510 |
| 33 | Myricetin-arabinoside/xylopyranoside isomer 6 | 16.4 | 449.0740 | 449.0725 | C<sub>20</sub>H<sub>18</sub>O<sub>12</sub> | 98.3 | 4.1 | 0 | 2023853 |
| 34 | Ellagic acid | 16.5 | 301.0008 | 300.9990 | C<sub>14</sub>H<sub>6</sub>O<sub>8</sub> | 98.8 | 4.7 | 581228 | 666363 |
| 35 | Hyperin | 16.6 | 463.0902 | 463.0882 | C<sub>21</sub>H<sub>20</sub>O<sub>12</sub> | 96.4 | 4.8 | 543800 | 38256714 |
| 36 | Isoquercitrin | 16.9 | 463.0902 | 463.0882 | C<sub>21</sub>H<sub>20</sub>O<sub>12</sub> | 97.0 | 4.8 | 0 | 10613899 |
| 37 | Reynoutrin | 17.5 | 433.0800 | 433.0776 | C<sub>20</sub>H<sub>18</sub>O<sub>11</sub> | 95.9 | 4.9 | 166248 | 11423580 |
| 38 | Guajaverin | 17.8 | 433.0800 | 433.0776 | C<sub>20</sub>H<sub>18</sub>O<sub>11</sub> | 97.9 | 4.9 | 248409 | 24326562 |
| 39 | Guavinoside A isomer 1 | 17.9 | 543.1170 | 543.1144 | C<sub>26</sub>H<sub>24</sub>O<sub>13</sub> | 98.1 | 4.8 | 129239 | 21268575 |
| 40 | Avicularin | 18.2 | 433.0800 | 433.0776 | C<sub>20</sub>H<sub>18</sub>O<sub>11</sub> | 96.7 | 4.9 | 997555 | 47045011 |
| 41 | Quercitrin | 19.1 | 447.0952 | 447.0933 | C<sub>21</sub>H<sub>20</sub>O<sub>11</sub> | 95.2 | 4.8 | 0 | 646862 |
| 42 | Myrciaphenone B | 19.2 | 481.1005 | 481.0988 | C<sub>21</sub>H<sub>22</sub>O<sub>13</sub> | 97.2 | 3.5 | 497641 | 15938384 |
| 43 | Guavinoside C | 19.7 | 585.0901 | 585.0886 | C<sub>27</sub>H<sub>22</sub>O<sub>15</sub> | 97.1 | 2.9 | 0 | 2780810 |
| 44 | Guavinoside B isomer 1 | 20.7 | 571.1475 | 571.1457 | C<sub>28</sub>H<sub>28</sub>O<sub>13</sub> | 97.2 | 3.1 | 253647 | 11833902 |
| 45 | Guavinoside B isomer 2 | 21.6 | 571.1475 | 571.1457 | C<sub>28</sub>H<sub>28</sub>O<sub>13</sub> | 97.2 | 3.1 | 0 | 59755164 |
| 46 | 2,6-dihydroxy-3-methy1-4-0-(6"-O-galloyl-glucopyranosyl)-benzophenone | 21.9 | 557.1321 | 557.1301 | C<sub>27</sub>H<sub>26</sub>O<sub>13</sub> | 96.9 | 3.6 | 167647 | 14564880 |

The use of fruits from a single commercial batch represents a limitation of the present study. Information regarding cultivar, geographical origin, harvest season, and objective maturity indices was unavailable, and therefore biological and batch-to-batch variability could not be assessed. Although independent extractions were performed, all fruit material originated from the same commercial batch, and extraction yield, and recovery were not determined. Consequently, the present study assesses reproducibility at the extraction and experimental levels but does not account for biological variability among independent fruit batches. Moreover, differences between peel and pulp cannot be unequivocally attributed to differences in their phytochemical composition. Since these factors may influence the phytochemical composition and biological activity of *P. guajava*, the present findings should be interpreted as representative of the commercial fruit batch investigated and should not be generalized to other cultivars, geographical origins, or growing conditions. Further studies using multiple independent and botanically characterized fruit batches, together with chemically standardized preparations, are required to establish the reproducibility and generalizability of these effects.

Beyond guava, numerous fruit-derived extracts have been reported to exhibit pancreatic lipase inhibitory activity, particularly those rich in polyphenols such as apple peel, grape pomace, pomegranate, berries and citrus by-products (Birari & Bhutani, 2007; Buchholz & Melzig, 2015). Although differences in extraction procedures and experimental protocols limit direct quantitative comparisons, these studies consistently indicate that flavonoids, ellagitannins, phenolic acids, and related phytochemicals play an important role in modulating lipase activity. In agreement with these observations, the metabolomic characterization performed in the present study identified several phenolic compounds, including ellagic acid derivatives, Guavin B, and Guavinoside C, as potential contributors to the inhibitory activity observed in guava extracts. These findings further support the view that fruit by-products constitute valuable sources of bioactive compounds with potential applications in the development of functional foods targeting lipid digestion.

### 3.3. In silico results

The compounds listed in Table 2 were analysed through both LBVS and SBVS to further explore their potential interactions with obesity-related molecular targets. The outcomes of the molecular shape similarity and docking studies assessments are presented in Figures 5 and 6, respectively (supplementary information is available in Table S1 and Table S2).

**Figure 4.**
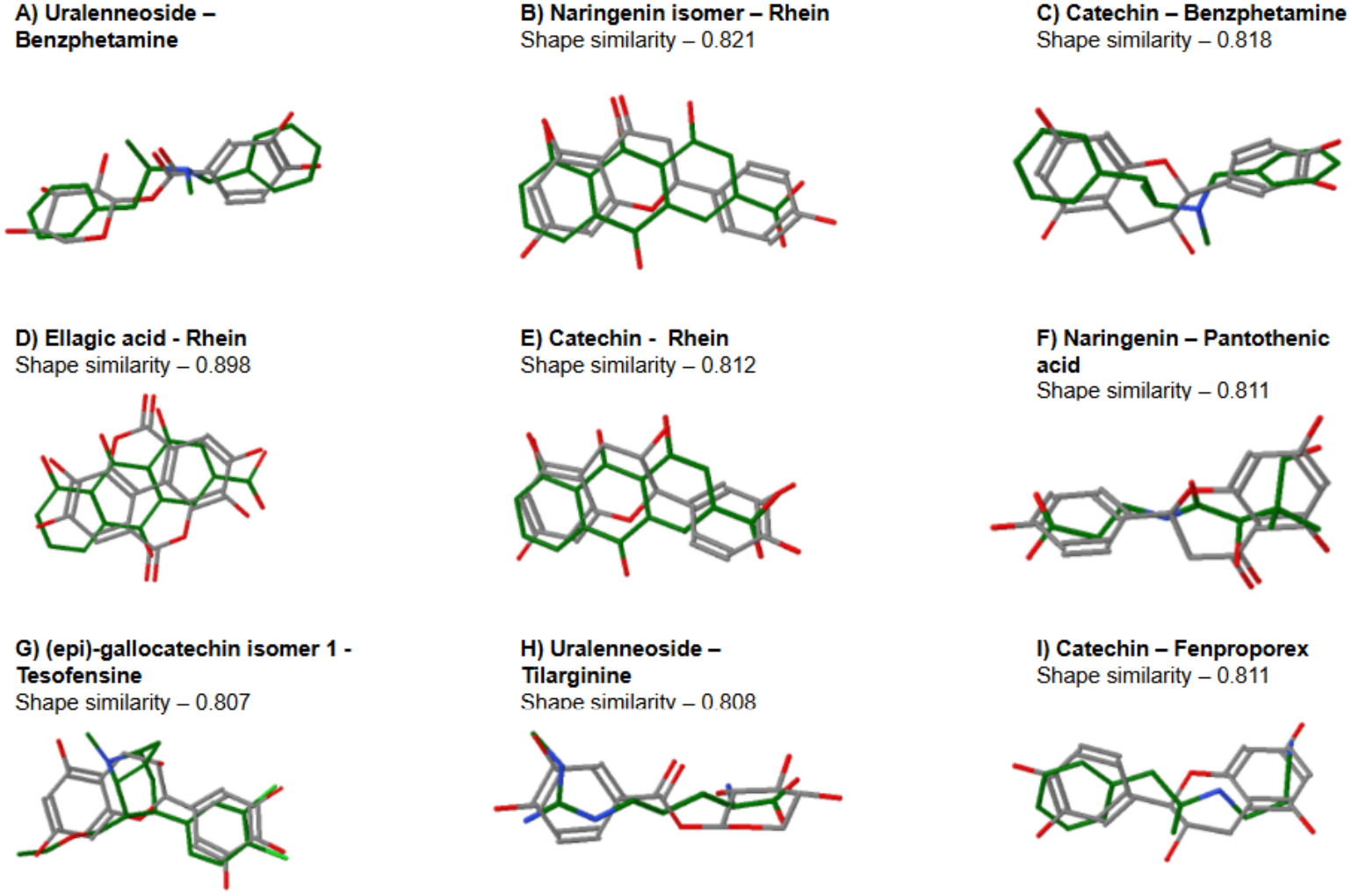
Structural similarity analysis between bioactive compounds identified in Psidium guajava extracts and reference compounds. 3-D molecular overlays illustrating the structural similarity between selected guava-derived compounds and known or experimental drugs, as predicted by the ligand-based virtual screening (LBVS) approach implemented in OBE-DB. Guava-derived compounds are represented in green, while reference compounds are shown in grey. The corresponding molecular shape similarity scores are indicated for each comparison (A–I), with higher values indicating greater structural resemblance.

**Figure 5.**
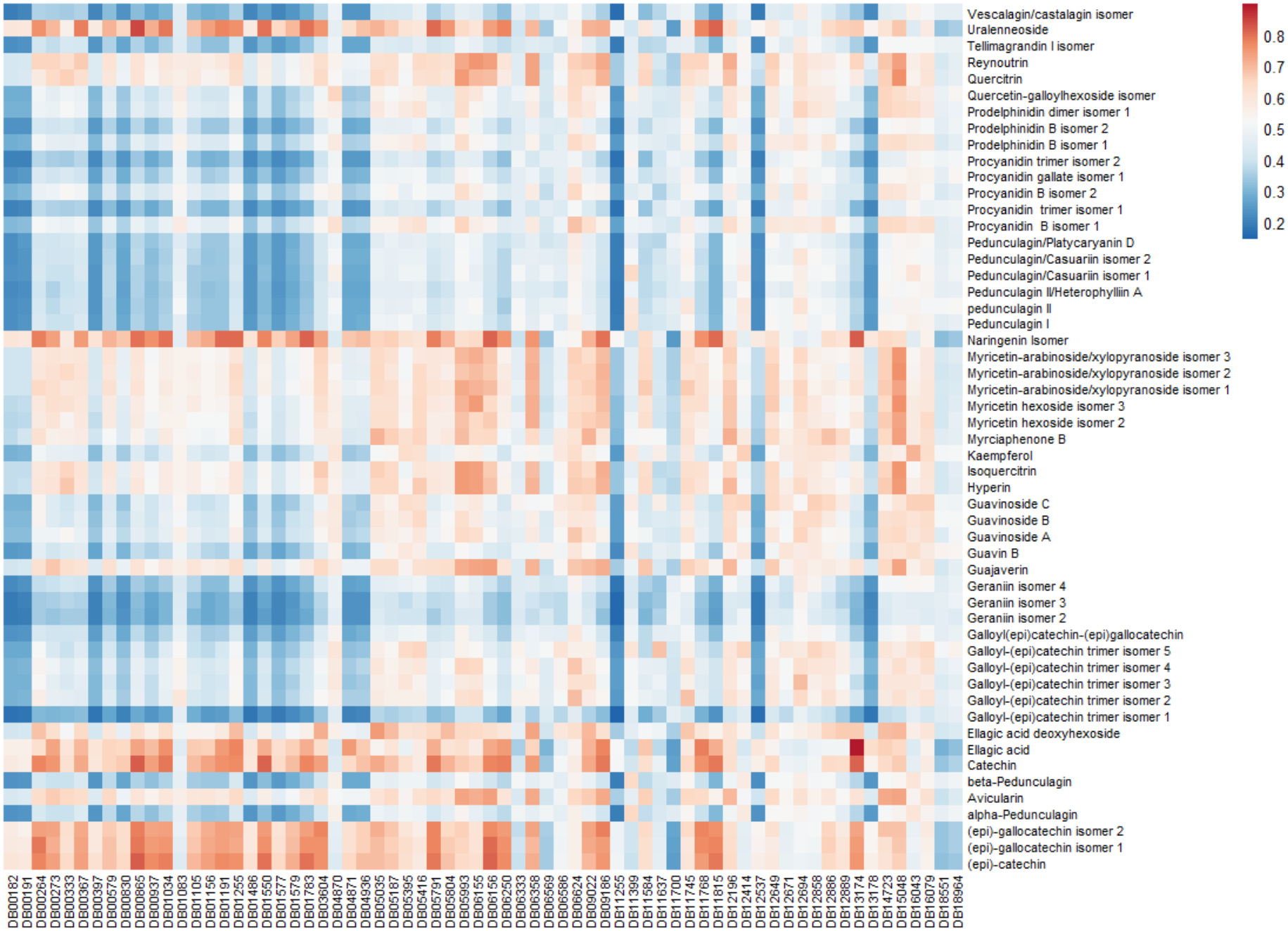
Heatmap displaying the molecular shape similarity results of *P. guajava* extract compounds compared with known anti-obesity compounds from the OBE-DB database. The colour scale indicates normalized similarity scores ranging from blue (no similarity) to red (highest similarity value). Each column represents each anti-obesity compound included in the OBE-DB database (curated from Drugbank), while each row is related to each compound from the extracts.

**Figure 6.**
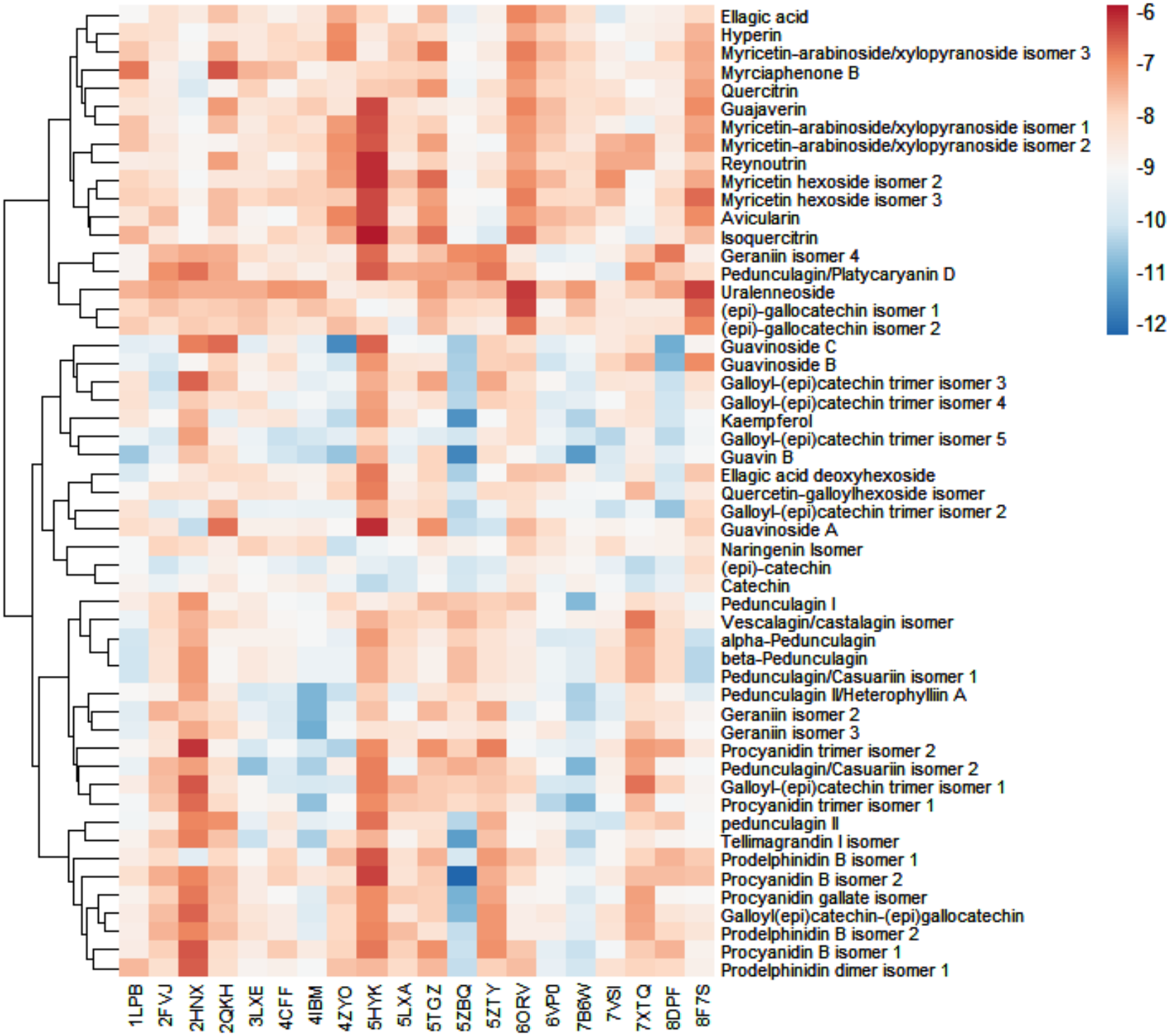
Heatmap illustrating the docking performance of guava extract compounds against obesity-related targets. The colour gradient represents docking scores ranging from red (less favorable predicted binding) to blue (most favourable predicted binding). Each column corresponds to the protein targets, while rows indicate the individual compounds identified in the extract. Protein names and corresponding PDB identifiers are provided in Supplementary Table 3.

The primary objective of these computational analyses was to complement the experimental pancreatic lipase inhibition assay by prioritizing candidate bioactive compounds and exploring their potential molecular interactions with pancreatic lipase. Additional obesity-related targets identified through the OBE-DB web server are discussed only to provide biological context and should not be interpreted as mechanisms demonstrated in the present study.

A detailed analysis of the docking results for the pancreatic lipase target (PDB ID: 1LPB) (Egloff et al., 1995) revealed several compounds with notably strong binding affinities (Figure 7A-C). Among them, guavin B exhibited the most favourable interaction, with a docking score of -10.66 kcal/mol, indicating a highly stable predicted ligand-protein complex. Importantly, the ligand was positioned within the catalytic pocket, in close proximity to His263, one of the catalytic residues of pancreatic lipase. However, the docking interaction analysis indicated that the predicted ligand stabilization was mainly supported by hydrogen bonds with Asp205, Glu233, Asn212, and Asn262, together with hydrophobic interactions involving Phe258, Phe215, Ile78, and Tyr114, and π–π stacking with Phe215, which may further contribute to ligand stabilization within the binding pocket. Although Guavin B was predicted to occupy the catalytic pocket, the present docking analysis alone does not confirm a productive inhibitory binding mode involving the complete catalytic machinery (Ser152, Asp176, and His263). Therefore, the proposed binding mode should be considered hypothesis-generating and requires further validation through complementary experimental studies.

**Figure 7.**
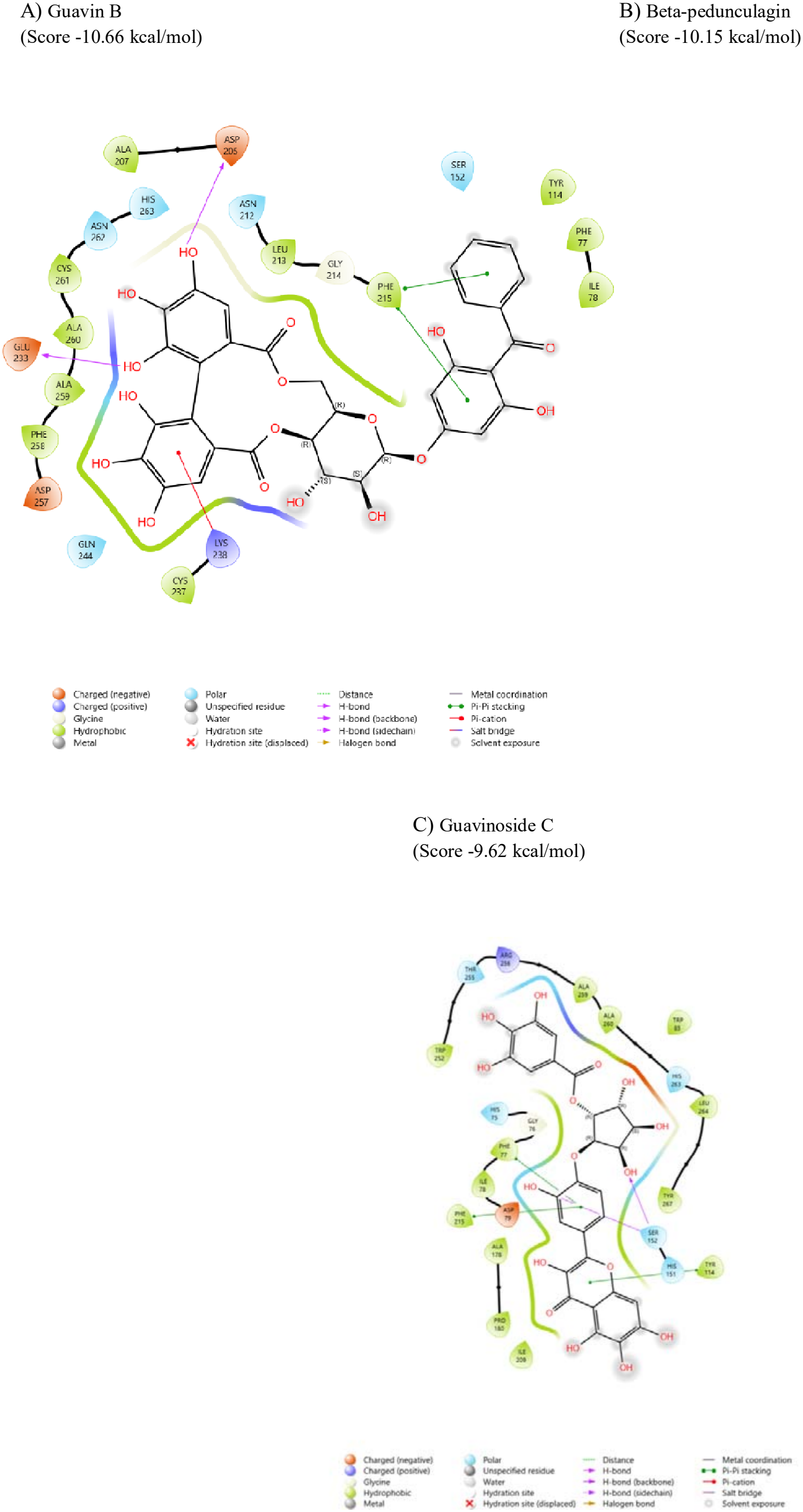
2D representations of docking results for the extract compounds with pancreatic lipase (PDB:1LPB). A) Predicted binding mode of Guavin B within the active site of pancreatic lipase based on molecular docking analysis. B) Binding interactions of beta-pedunculagin with pancreatic lipase. C) Predicted binding interactions of Guavinoside C with pancreatic lipase.

Notably, the presence of multiple hydroxyl groups in the structure promotes a multidentate interaction pattern, a characteristic feature of polyphenolic compounds with reported enzyme inhibitory activity. This structural feature has been widely associated with enhanced binding affinity and inhibitory potential against digestive enzymes, including pancreatic lipase (Martinez-Gonzalez et al., 2017; McDougall et al., 2005). Although pancreatic lipase naturally recognizes highly hydrophobic triglyceride substrates, polyphenolic inhibitors such as Guavin B can establish a complementary binding mode through a combination of hydrogen bonds mediated by their hydroxyl groups and hydrophobic and π–π interactions involving their aromatic rings, thereby contributing to the stabilization of the ligand within the binding pocket.

In addition, as shown in Figure 7B, beta-pedunculagin also exhibited a strong binding profile within the enzyme cavity, driven by multiple hydrogen bonds with residues such as Arg337, Asp331, Thr329, and Gly236. The interaction with Arg337 is particularly relevant, as it may enhance ligand stabilization through electrostatic contributions. Furthermore, additional contacts with residues such as Asp328, Asp389, and Glu13 reinforce the polar interaction network (Allal et al., 2023). Hydrophobic interactions with residues including Tyr369, Phe386, Pro235, and Leu41 support the accommodation of the ligand within the binding pocket (Egloff et al., 1995). Similar to Guavin B, the abundance of hydroxyl groups facilitates the formation of multiple hydrogen bonds, reinforcing the typical behavior of polyphenols. Unlike Guavin B, however, the predicted binding pose of β-pedunculagin did not involve direct interactions with the catalytic triad residues, suggesting a distinct mode within the predicted binding pocket rather than direct engagement with the catalytic machinery. Several other molecules, including pedunculagin/casuariin, and alpha-Pedunculagin, showed docking scores close to or exceeding - 10 kcal/mol, reinforcing the notion that hydrolysable tannins exhibit a strong affinity for the pancreatic lipase binding pocket. These compounds belong to the class of ellagitannins, a group of polyphenolic molecules associated with diverse biological activities. In this sense, pedunculagin has been associated with beneficial effects on lipid metabolism and the attenuation of metabolic alterations under obesogenic conditions, partly through their antioxidant and anti-inflammatory properties (Al-Sayed & Esmat, 2016; Snarska et al., 2024). Further compounds such as ellagic acid, geraniin isomer 1, and Guavinoside C also demonstrated favourable interactions, with docking energies below -9.5 kcal/mol, reinforcing their relevance as potential ligands for this target. Previous reports have described beneficial effects of these compounds on lipid metabolism (Cheng et al., 2016; Xu et al., 2021) an effect that could be partly mediated by lipase inhibition. It is important to note that, although Guavinoside C exhibited favourable docking interactions with pancreatic lipase, the current scientific evidence regarding its biological activity remains limited. Guavinoside C can be considered a structurally promising phenolic compound with advantageous potential; however, there is a lack of robust in vivo or clinical studies specifically evaluating its isolated effects (Butt et al., 2025; Matsuzaki et al., 2010). These findings highlight the need for further studies to clarify whether the predicted interactions translate into measurable biological effects.

In parallel with docking analyses, molecular similarity calculations (LBVS) provided additional evidence supporting the potential of several *P. guajava* constituents (Figure 4). Among the evaluated compounds, ellagic acid exhibited the highest shape similarity score (0.89), showing a strongest structural resemblance to compound Rhein (DB13174). Similarly, compounds like naringenin and catechin showed shape similarity score above 0.80 with Rhein, indicating a high degree of structural similarity. Rhein is a well-characterized anthraquinone derivative widely reported for its metabolic regulatory properties, including anti-obesity, hypolipidemic, and antidiabetic effects, which have been associated with the modulation of lipid metabolism, adipogenesis, and energy homeostasis (Liu et al., 2011; Sheng et al., 2012; Y. X. Zhou et al., 2015). Despite this strong preclinical evidence, direct clinical studies evaluating Rhein as a standalone compound remain scarce, which may be partially attributed to its limited bioavailability and potential safety concern (Almezgagi et al., 2020). However, its pharmacological relevance is supported by the clinical use of diacerein, a prodrug that is metabolized into rhein in vivo and has been evaluated in human studies, primarily for osteoarthritis and more recently for metabolic-related disorders (Leite et al., 2019). Notably, emerging clinical evidence suggests that diacerein may exert beneficial effects on inflammation and insulin sensitivity, key processes involved in obesity and metabolic syndrome (Cardoso et al., 2017; Ramos-Zavala et al., 2011). Therefore, although clinical validation of rhein itself is still limited, the therapeutic outcomes observed with its active metabolite reinforce the translational potential of rhein-associated mechanisms in the management of obesity-related conditions

Moreover, shape similarity above 0.80 were observed for uralenneoside and catechin, relative to Benzphetamine (DB00865), indicating a relevant degree of structural similarity. Benzphetamine is a sympathomimetic amine historically used as an anorectic agent for short-term obesity management, exerting its effects primarily through the stimulation of the central nervous system and suppression of appetite (Spencer et al., 2015). Although the mechanism of action of benzphetamine is fundamentally different from that of polyphenolic compounds, the structural similarity suggests that uralenneoside and catechin may share certain molecular features relevant for biological activity. Additionally, compounds such as naringenin, (epi)-gallocatechin, and (epi)-catechin exhibited shape similarity scores of 0.809, 0.806, and 0.815, respectively, relative to tesofensine (DB06156), indicating a notable degree of structural similarity. Tesofensine is a centrally acting agent originally developed for neurodegenerative disorders and later investigated for obesity treatment due to its potent appetite-suppressing effects, mediated through the inhibition of monoamine reuptake (dopamine, noradrenaline, and serotonin) (Astrup et al., 2008). The structural similarity between guava-derived bioactive compounds and established anorectic agents, such as benzphetamine and tesofensine, suggests that their therapeutic potential in obesity management may extend beyond pancreatic lipase inhibition. These findings warrant further investigation into whether guava constituents exert a multi-target effect by additionally modulating appetite through anorectic pathways.

Finally, uralenneoside and naringenin exhibited shape similarity scores of 0.807 and 0.802, respectively, relative to tilarginine (DB11815), indicating a moderate but relevant degree of structural similarity. Tilarginine is a selective inhibitor of nitric oxide synthase (NOS) that has been investigated for its potential role in cardiovascular conditions, particularly in the regulation of vascular tone and nitric oxide production (Y. Zhou et al., 2024). Although tilarginine is not directly associated with anti-obesity therapy, its involvement in nitric oxide signaling pathways is of particular interest, as these pathways are known to influence cardiovascular homeostasis, adipose tissue function, and lipid metabolism (Król & Kepinska, 2020).

Importantly, the shape similarity analysis served as a complementary strategy to identify compounds sharing structural features with molecules previously associated with anti-obesity activity. The subsequent molecular docking analysis was performed independently to evaluate whether these compounds could also interact with pancreatic lipase, thereby providing a plausible mechanistic hypothesis linking their structural similarity with a potential contribution to obesity management.

Taken together, the combined SBVS and LBVS analyses provide complementary computational evidence for prioritizing compounds for future experimental validation. In particular, the docking analyses support pancreatic lipase as the primary molecular target investigated in this study, whereas the structural similarity analyses provide additional biological context by identifying relationships with compounds previously associated with other obesity-related pathways. These complementary computational findings should therefore be regarded as hypothesis-generating and do not constitute evidence that the additional mechanisms are involved in the pancreatic lipase inhibitory activity demonstrated experimentally.

Although the present study demonstrates pancreatic lipase inhibitory activity of guava peel and pulp extracts under the experimental conditions employed, these findings should be interpreted as preliminary evidence obtained from an in vitro digestion model. Pancreatic lipase inhibition represents only one of the mechanisms potentially involved in obesity management, and the physiological relevance of the observed effects remains to be established. Future studies should evaluate the gastrointestinal stability and bioaccessibility of the identified phytochemicals, their effective concentrations after dietary intake, potential interactions with food matrices, safety and cytotoxicity, as well as their biological effects in relevant cellular and in vivo models before considering functional-food or weight-management applications.

## 4. Conclusion

This study demonstrates that *P. guajava* peel and pulp extracts inhibit pancreatic lipase activity under the experimental conditions employed, with peel extracts showing slightly greater inhibitory activity than pulp extracts. These results identify guava peel as a promising source of bioactive compounds for the future identification of natural pancreatic lipase inhibitors. The higher efficacy observed for the peel is consistent with its richer phytochemical profile, characterized by a high abundance of polyphenols and ellagitannins.

Importantly, while previous studies have reported lipase inhibition by guava extracts and by-products, the present work provides comparison between peel and pulp fractions under the same experimental conditions and integrates in vitro lipase inhibition assay with metabolomic characterization and computational prioritization of candidate bioactive compounds. These results substantiate the potential of guava peel as a valuable source of bioactive compounds, prompting further mechanistic and functional research.

The integration of in vitro lipase inhibition assays with in silico analyses provided complementary evidence supporting the potential interaction of several guava-derived compounds with pancreatic lipase and other obesity-related molecular targets. These computational predictions provide hypotheses for future experimental validation but should not be interpreted as evidence of biological efficacy. Key molecules such as Guavin B and Guavinoside C showed strong predicted interactions with the catalytic site of pancreatic lipase, while similarity analyses revealed structural relationships with known anti-obesity drugs, suggesting possible multi-target effects beyond enzyme inhibition.

A distinctive strength of this work lies in the use of a highly specialized in vitro pH-stat system, which enables a dynamic and physiologically relevant evaluation of lipolysis. Notably, this experimental platform has previously demonstrated its translational value by enabling the identification of silibinin as a pancreatic lipase inhibitor (Del Castillo-Santaella et al., 2021), leading to the filing of a patent. This reinforces its robustness as a screening tool for bioactive compounds with therapeutic potential.

Nevertheless, further studies, particularly in vivo studies and well-designed human clinical trials, are warranted to determine whether the pancreatic lipase inhibitory activity observed in vitro translates into physiologically relevant effects, as current evidence does not allow direct extrapolation of in vitro inhibitory effects to effective dietary doses in humans.

## Acknowledgements

The supercomputing resources used in this work have been supported by the Plataforma Andaluza de Bioinformatica of the University of Malaga, and by the supercomputing infrastructure of the NLHPC (ECM-02, Powered@NLHPC). The AlCl3 and the CH3COOK reagents were kindly provided by Dr. Pedro Díaz Vivancos and Mª Carmen Martí Ruíz (CEBAS-CSIC), respectively.

## Supplementary

Supplementary data associated with this article can be found in the online repository Zenodo at 10.5281/zenodo.21491631

## Author contributions: CRediT

### Elena Murcia-García

Conceptualization. Formal analysis. Investigation. Validation. Writing – original draft. Writing – review & editing. **Teresa del Castillo Santaella**: Investigation. Validation. Formal analysis. Writing – review & editing. **Aixa Aguilera Garrido**: Investigation. Methodology. Writing – review & editing. **Miguel Angel Fernandez-Rodriguez**: Methodology. Resources. Writing – review & editing. **Julia Maldonado**: Investigation. Validation. Formal analysis. Writing – review & editing. **Carlos Martínez-Cortés**: Data curation. Formal analysis. Methodology. Software. Writing – review & editing. **Diego José López Cánovas**: Investigation. Methodology. Resources. Writing – review & editing. **Fernando Vallejo-Mellado:** Investigation. Methodology. Resources. Writing – review & editing. **Juan Antonio Giménez Bastida**: Investigation. Methodology. Resources. Funding. Writing – review & editing. ***Juan* José Hernández-Morante**: Conceptualization. Investigation. Supervision. Validation. Funding. Writing – review & editing. **Horacio Pérez-Sánchez**: Conceptualization. Funding acquisition. Methodology. Resources. Supervision. Writing – review & editing

