## Supporting Information for "Effect of Bioactive Components Derived from Pulp and Peel Extracts of *Psidium Guajava* on Pancreatic Lipase and their Potential Role in Obesity Management"

**Juan José Hernández Morante, PhD**: jjhernandez@ucam.edu

**Horacio Pérez Sánchez, PhD:** hperez@ucam.edu

### 1. Supplementary Tables

#### **1.1. Supplementary Table S1**. Molecular shape similarity results from OBE-DB web server. **Provided as a separate excel file.**

#### **1.2. Supplementary Table S2.** Molecular docking results from OBE-DB web server.

**Provided as a separate excel file.**

#### **1.3. Supplementary Table 3**. Protein names and corresponding PDB identifiers in OBE-DB web server employed in molecular docking calculations.

| **Protein target name** | **PDB code** | **Biological function** | **Desired effect** |
| --- | --- | --- | --- |
| Neuropeptide Y receptor (NPYR) | 5ZBQ [1] | Plays a critical role in the regulation of energy balance, appetite, and metabolism (1) | Inhibition |
| Glucagon-like peptide-1 receptor (GLP1R) | 6ORV [2] | It is primarily activated by glucagon-like peptide-1 (GLP-1), a hormone secreted by the intestine in response to food intake. GLP-1R plays a key role in regulating glucose homeostasis and appetite (5) | Activation |
| Glucose-dependent insulinotropic polypeptide receptor GIPR | 2QKH [3] | Hormone released in response to food intake, potentiate insulin secretion from pancreatic beta cells after oral glucose ingestion (6) | Activation |
| Insulin receptor (IR) | 4IBM [4] | It plays a central role in regulating glucose metabolism and energy homeostasis. It is a receptor tyrosine kinase that is activated by the binding of insulin, a hormone secreted by the pancreas in response to elevated blood glucose levels (8) | Activation |
| Adiponectin receptor protein 2 (ADIPOR2) | 5LXA [5] | It mediates the effects of adiponectin, a hormone predominantly secreted by adipocytes (fat cells) (9) | Activation |
| Delta-opioid receptor (OPRD) | 8F7S [6] | Regulation of food intake (11) | Inhibition |
| 5-hydroxytryptamine receptor 2C (HTR2C) | 8DPF [7] | Activated by serotonin (5-HT), the 5-HT2C receptor is widely expressed in the brain, especially in regions such as the hypothalamus, which is crucial for regulating energy balance and appetite (12) | Activation |
| G-protein coupled bile acid receptor 1 (TGR5) | 7XTQ [8] | Plays a significant role in regulating metabolic processes, including energy expenditure, glucose metabolism, and lipid homeostasis (14) | Activation |
| Cannabinoid receptor 1 (CB1R) | 5TGZ [9] | Involved in regulating functions like mood, memory, appetite, and energy balance (16) | Inhibition |
| Cannabinoid receptor 2 (CB2R) | 5ZTY [10] | Impact on energy balance and fat metabolism (17) | Activation |
| Pancreatic lipase | 1LPB [11] | Secreted by the pancreas. Plays a crucial role in the digestion of dietary fats (18) | Inhibition |
| Diacylglycerol Acyltransferase 1  (DGAT1) | 6VP0 [12] | Synthesizes triacylglycerides and is required for dietary fat absorption (19) | Inhibition |
| Sodium/glucose cotransporter 2 (SGLT2) | 7VSI [13] | Mediates the reabsorption of the majority of filtrated glucose in the kidney (21) | Inhibition |
| Alpha 1B adrenergic receptor (ADRA1B) | 7B6W [14] | Have been shown to play a role in the regulation of fat metabolism and energy expenditure (22) | Activation |
| Peroxisome proliferator-activated receptor-gamma (PPARG) | 2FVJ [15] | Plays a central role in the regulation of lipid metabolism, glucose homeostasis, and adipogenesis (24) | Activation |
| Stearoyl-coenzyme A desaturase-1 (SCD1) | 4ZYO [16] | Important role in lipid metabolism (26) | Inhibition |
| Peroxisome proliferator-activated receptor alpha (PPARA) | 5HYK [17] | Involved in the regulation of the metabolic homeostasis (28) | Activation |
| 5'-AMP-ACTIVATED PROTEIN KINASE (AMPK) | 4CFF [18] | Plays a major role in regulating cellular energy balance by sensing and responding to increases in AMP/ADP concentration relative to ATP (30) | Activation |
| Fatty acid-binding protein, adipocyte (FABP4) | 2HNX [19] | Involved in the transport and storage of lipids (31) | Inhibition |
| Carbonic anhydrase 1 | 3LXE [20] | May influence processes like lipogenesis and lipolysis by modulating the local acid-base environment (34) | Inhibition |

**Table S3.** Pharmaceutical targets of obesity for SBVS in the OBE-DB experiment database.

### 2. Supplementary Figures

#### **2.1. Supplementary Figure S1**. Two-dimensional interaction diagrams were generated to provide a detailed representation of the predicted binding modes of the seven selected *Psidium guajava*-derived compounds with pancreatic lipase. These representations illustrate the main ligand–protein interactions identified from the OBE-DB docking analysis, including hydrogen bonds, hydrophobic contacts, π-interactions, and other relevant contacts with residues within or surrounding the binding region.

a) alpha pedunculagin

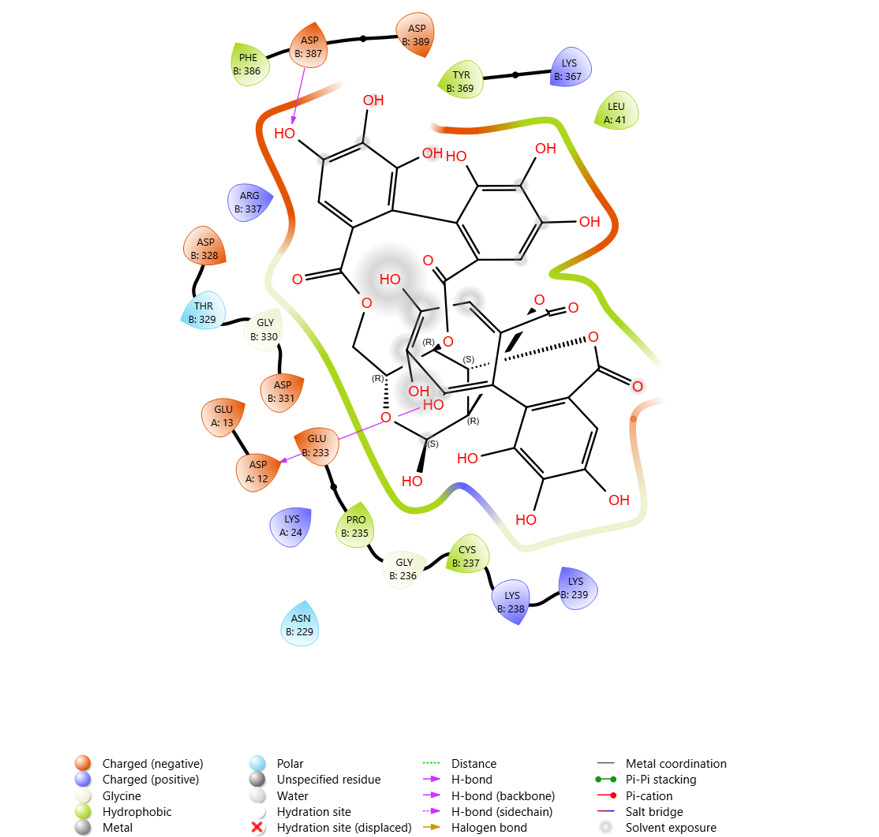

b) ellagic acid deoxy
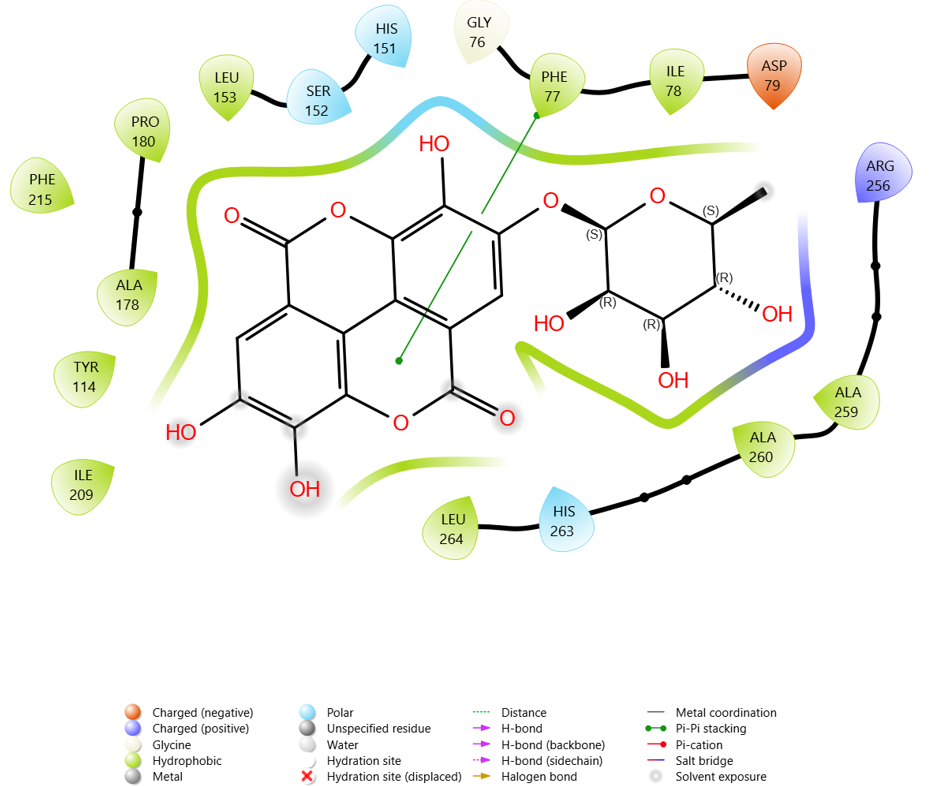

c) geraniin isomer 1
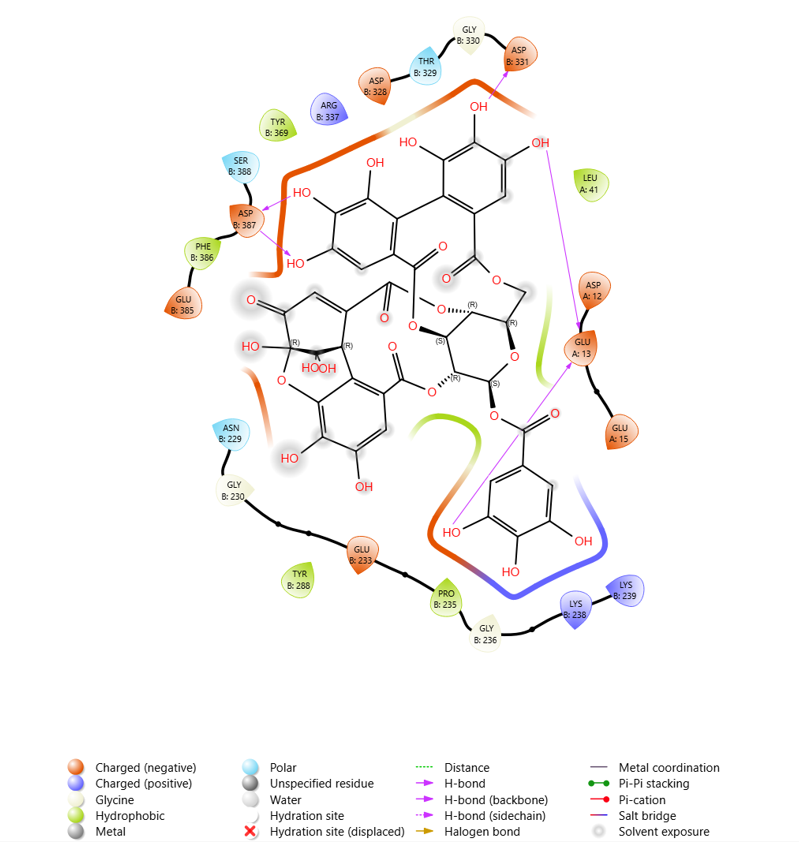

d) geraniin isomer 2
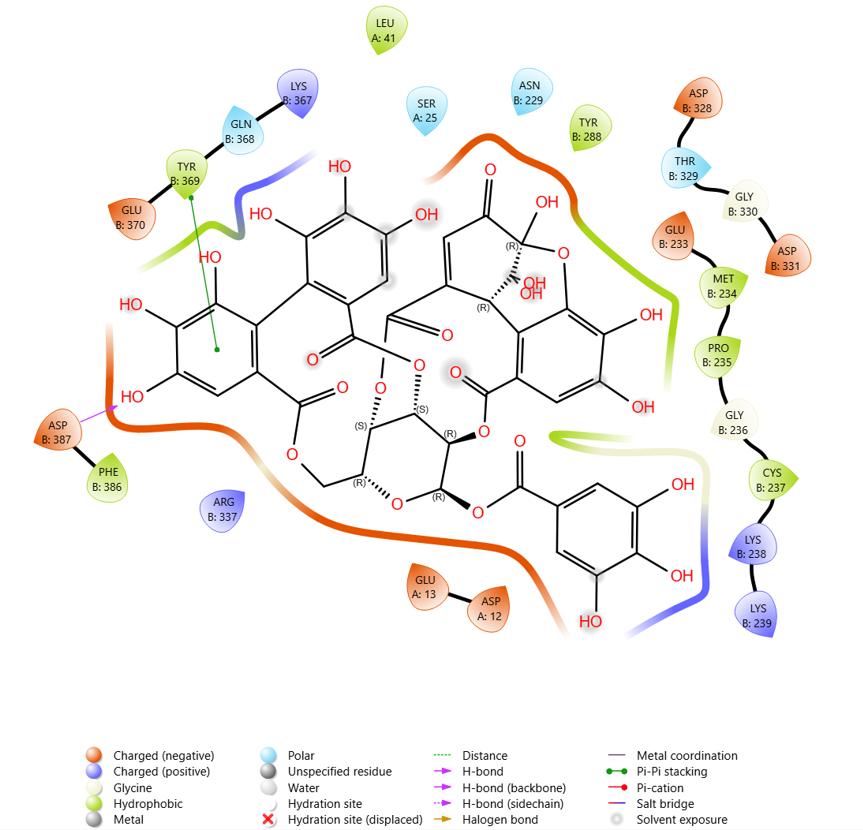

e) pedunculagin casuariin isomer 2

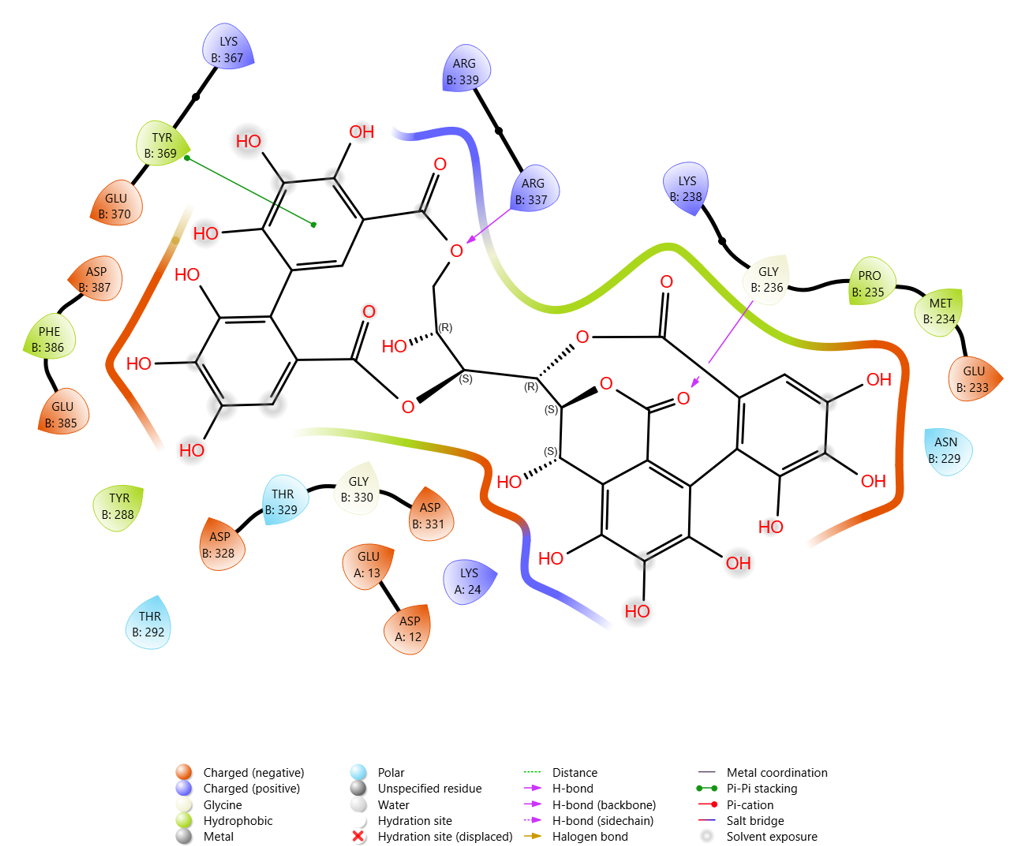

f) pedunculagin casuariin isomer
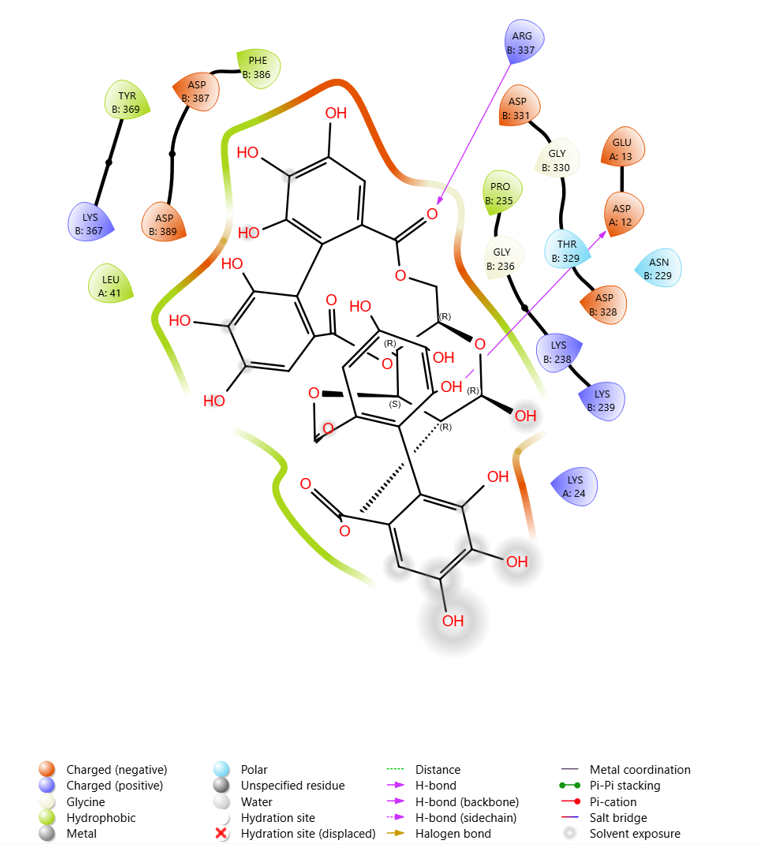

Figure S1. Predicted interactions between selected *Psidium guajava*-derived compounds and pancreatic lipase. Two-dimensional interaction diagrams showing the predicted binding modes of seven selected compounds identified in guava peel and/or pulp extracts with pancreatic lipase (PDB ID: 1LPB), obtained from the structure-based virtual screening analysis performed using OBE-DB. The diagrams depict the main ligand–protein interactions and the amino acid residues surrounding the predicted binding region. Interaction types are represented according to the colour and symbol legend shown in each panel. (A) alpha pedunculagin; (B) ellagic acid deoxy; (C) geraniin isomer 1; (D) geraniin isomer 2; (E) pedunculagin casuariin isomer 2; (F) pedunculagin casuariin isomer.

#### **2.2. Supplementary Figure S2.** UHPLC-QTOF-MS total ion chromatograms (TIC) of Psidium guajava peel (upper panel) and pulp (lower panel) extracts, obtained in negative electrospray ionization mode (ESI−).

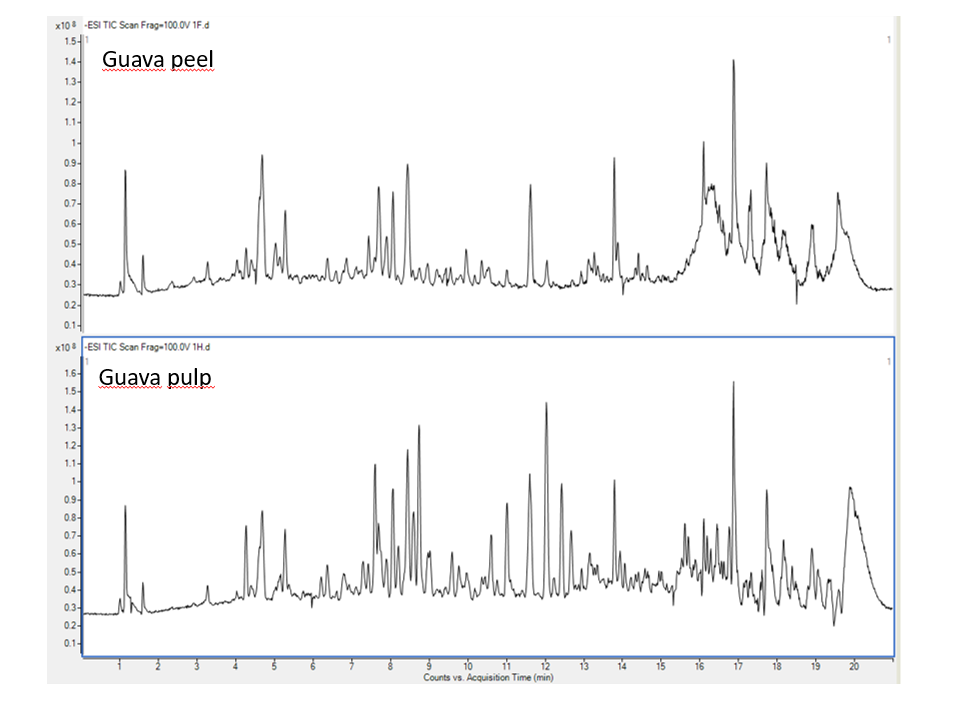

Figure S2. UHPLC-QTOF-MS chromatographic profiles of Psidium guajava peel and pulp extracts. Total ion chromatograms (TIC) obtained in negative electrospray ionization mode (ESI−), showing the chromatographic profiles of guava peel (upper panel) and pulp (lower panel) extracts. The x-axis represents retention time (min), while the y-axis represents relative ion signal intensity.

### 3. References

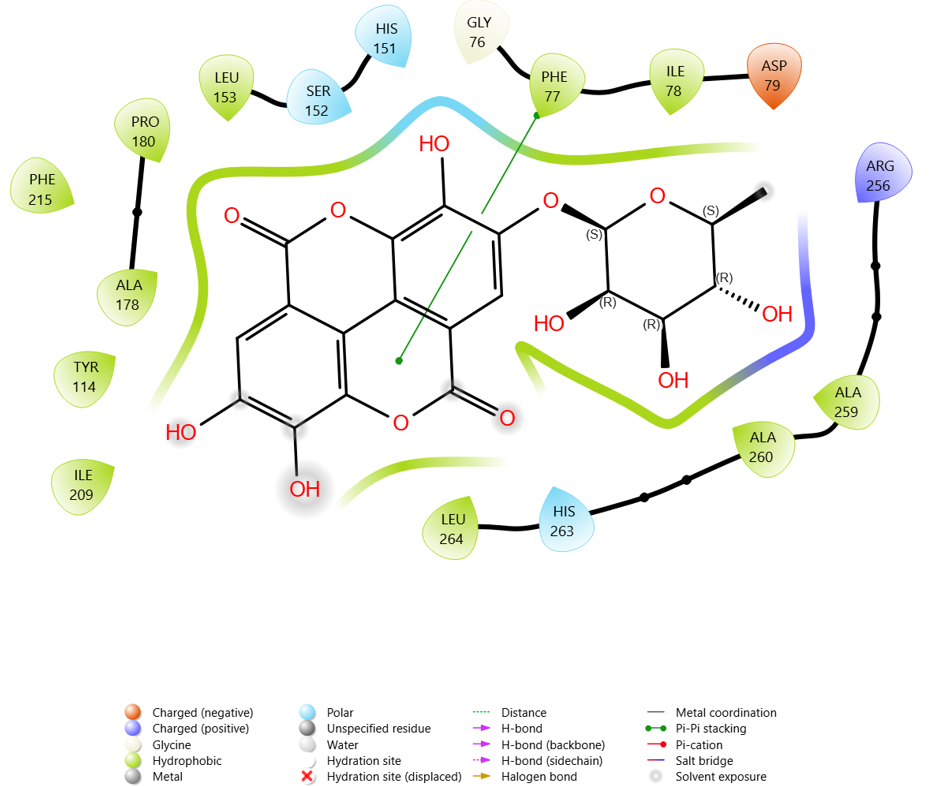
